# Sustained loss of regenerative competency in axolotl limbs following hedgehog signaling inhibition

**DOI:** 10.64898/2026.12.22.775909

**Authors:** Timothy G. Curtis, Ramya Ailuri, Elena Singer-Freeman, Jacob E. Barrett, Michael C. Speed, Mary Alice Hussey, Jordan Lang, Annika Miocevich, Marko E. Horb, Joshua D. Currie

## Abstract

Regenerative competency varies across vertebrates, but these differences are difficult to compare across species with divergent phenotypic outcomes. To address this, we developed a tractable system for moving axolotls between regenerative and non-regenerative outcomes. Inhibiting hedgehog signaling with the Smoothened antagonist BMS-833923 during blastema formation produces cartilaginous “spikes” that closely resemble the regenerates of non-regenerative *Xenopus* froglets. Treating uninjured limbs weeks before amputation also produces spikes, revealing a hedgehog-dependent competency that is maintained prior to injury. The two types of spikes behave differently upon re-amputation: pre-injury spikes restore patterning after secondary amputation, whereas blastema-generated spikes show durable and progressively worsening regenerative failure. Transcriptomic profiling identified a shared signature of reduced hedgehog target gene expression across pre-injury spikes, blastema-generated spikes, and failed spike re-amputations, along with paradigm-specific changes in lipid metabolism and extracellular matrix gene expression. The axolotl spike phenotype can be rescued by pre-injury or acute administration of Smoothened agonist (SAG), which durably restores regenerative competency. BMS-treated axolotl limbs therefore provide an intraspecies model for dissecting mechanisms that poise tissues for regenerative success.

## Introduction

Regenerative competency, the ability to restore lost tissue, depends on extracellular signals produced after injury and the specific cellular responses that they elicit. These responses include the initial recruitment of inflammatory cells (Godwin et al., 2013), cell cycle re-entry (Wagner et al., 2017), and the transition of injury-responsive cells toward transcriptional states that can contribute to new tissue formation (Gerber et al., 2018; Geurtzen et al., 2014). Although research has focused primarily on post-injury responses, the pre-injury environment may play a key role in maintaining a regeneration-permissive state. This could involve preserving genomic accessibility of pro-regenerative gene programs (Kang et al., 2016; Kawaguchi et al., 2024), sustaining a cellular microenvironment biased toward remodeling and regrowth, or “priming” cell cycle re-entry and proliferation organism-wide (Johnson et al., 2018). Understanding the mechanisms that predispose tissues toward regeneration could inform interventions to improve human tissue repair (Brown et al., 2026).

Animals display a wide range of regenerative competencies. In regeneration-incompetent species, repair is marked by incomplete tissue recovery, scar formation, and cell death (Aztekin and Storer, 2022). In contrast, regeneration-competent species are capable of scar-free healing, restoration of missing tissue, and even whole-body reconstitution (Fraser et al., 2020; Iaizzo et al., 2012; Qin et al., 2023; Reddien and Sánchez Alvarado, 2004). To identify the factors that make regeneration possible, cross-species comparisons are typically made either among regeneration-competent species or between regeneration-competent and -incompetent species. Such comparisons have provided insight into the mechanisms that bias repair toward regeneration, but large evolutionary distances and divergence in gene orthology and expression make it difficult to separate species-specific factors from those shared across regenerative contexts. Comparisons can also be made within species that lose regenerative competency over time, such as the loss of limb regeneration between tadpole and post-metamorphic froglet stages in *Xenopus* (Dent, 1962) or the loss of heart regeneration in postnatal mice (Porrello et al., 2011). Together, these complementary comparisons highlight mechanisms that change over evolution or life history to shape post-injury outcomes.

Limb regeneration in amphibians illustrates both the benefits and limitations of comparative approaches. The Mexican axolotl, *Ambystoma mexicanum*, retains the ability to regenerate limbs throughout life, whereas the African clawed frog, *Xenopus laevis*, can regrow limb buds only during tadpole stages. This capacity declines during metamorphosis, such that post-metamorphic froglets produce only a cartilaginous spike after limb amputation. Although these two taxa diverged approximately 290 million years ago (Kumar et al., 2017), they remain useful comparators for distinguishing factors that affect regenerative outcomes.

Several mechanisms might explain why froglets fail to regenerate a fully patterned limb. Single-cell RNAseq comparisons of regenerating axolotl and *Xenopus* limbs suggested that froglet cells fail to reach a multipotent progenitor state (Lin et al., 2021). Other work suggests that, as *Xenopus* limbs lose regenerative competence during tadpole development, secreted inhibitors block formation of the blastema, the mass of regenerative cells that forms after amputation (Aztekin et al., 2021). Together, these findings suggest that signals required for patterned outgrowth are absent or actively suppressed in froglet limbs. One candidate is Sonic hedgehog (Shh) signaling, a developmental pathway that is redeployed during limb regeneration in both axolotl and Xenopus tadpoles. The *Shh* limb enhancer (ZRS) is hypermethylated in froglet limbs compared to tadpole and axolotl limbs (Yakushiji et al., 2007) and is not activated during froglet limb regeneration (Tada et al., 2023), suggesting that ligand expression is suppressed after metamorphosis. Although exogenous SHH applied to froglet limbs increases proliferation and chondrogenesis, it does not rescue limb regeneration (Lin et al., 2013; Yakushiji et al., 2009). This suggests that the ability to respond to SHH, rather than to produce it, may be required to re-establish regenerative competency. Studies in axolotl have focused on SHH ligand expression during blastema formation, but whether a maintained competency to respond to SHH also shapes regenerative outcomes remains unclear.

Here, we investigate how pharmacological inhibition of Shh signaling affects regenerative competency in two contexts: (i) during regeneration, and (ii) in homeostatic limbs weeks before amputation. We show that both treatments produce limbs with morphology resembling the hypomorphic limb “spikes” of *Xenopus* froglets. Upon re-amputation, these spikes diverge in their regenerative competency: spikes produced by inhibition during regeneration remain regeneration-incompetent, whereas spikes produced by inhibition of homeostatic tissue recover full regeneration. Shh inhibition affects a shared set of transcriptionally regulated processes regardless of treatment timing, but re-amputated spikes display a divergent pro-fibrotic transcriptional program and progressively degraded tissue growth. Regenerative competency can be restored by providing Smoothened agonist (SAG) weeks before spike re-amputation or during spike regeneration. Because competency can be both removed and restored, this system provides a tractable model for comparing regeneration-competent and -incompetent outcomes within a single genetic background at the same life history stage.

## Results

### Hedgehog signaling inhibition with BMS-833923 causes “spike” formation during limb regeneration

To assess how Sonic hedgehog (Shh) pathway inhibition affects axolotl limb regeneration, we used BMS-833923 (BMS), a small-molecule inhibitor of the membrane receptor Smoothened (SMO) (Armstrong et al., 2017). We selected a working concentration that reliably reproduced previously reported limb development phenotypes (Purushothaman et al., 2022)(Supplementary Fig. 1a, 1b). Limbs were amputated mid-zeugopod and treated with either BMS or vehicle control (ethanol) beginning at 6 days post-amputation (dpa), when Shh expression first becomes detectable in the blastema (Nacu et al., 2016; Torok et al., 1999) and a timepoint at which hedgehog inhibition blocks regeneration (Nacu et al., 2016). Drug-containing holding solution was refreshed every 48 hours (four solution changes in total) until 14 dpa, after which animals were returned to untreated holding water and allowed to regenerate (Fig. 1a). By 21 dpa, cartilage condensations were visible in both conditions: vehicle-treated blastemas had begun forming digit condensations, whereas BMS-treated limbs showed a single cartilage protrusion extending from a fused radius and ulna (Fig. 1b,1c, Supplementary Fig. 2a), resembling the phenotype produced by high-dose cyclopamine during axolotl limb regeneration (Roy and Gardiner, 2002). This cartilaginous “spike,” surrounded by soft tissue, continued to elongate through 35 dpa and had not recovered normal patterning by 95 dpa (Fig. 1e). The regenerated spikes were significantly smaller in area than vehicle-control regenerates (Fig. 2c).

**Figure 1.**
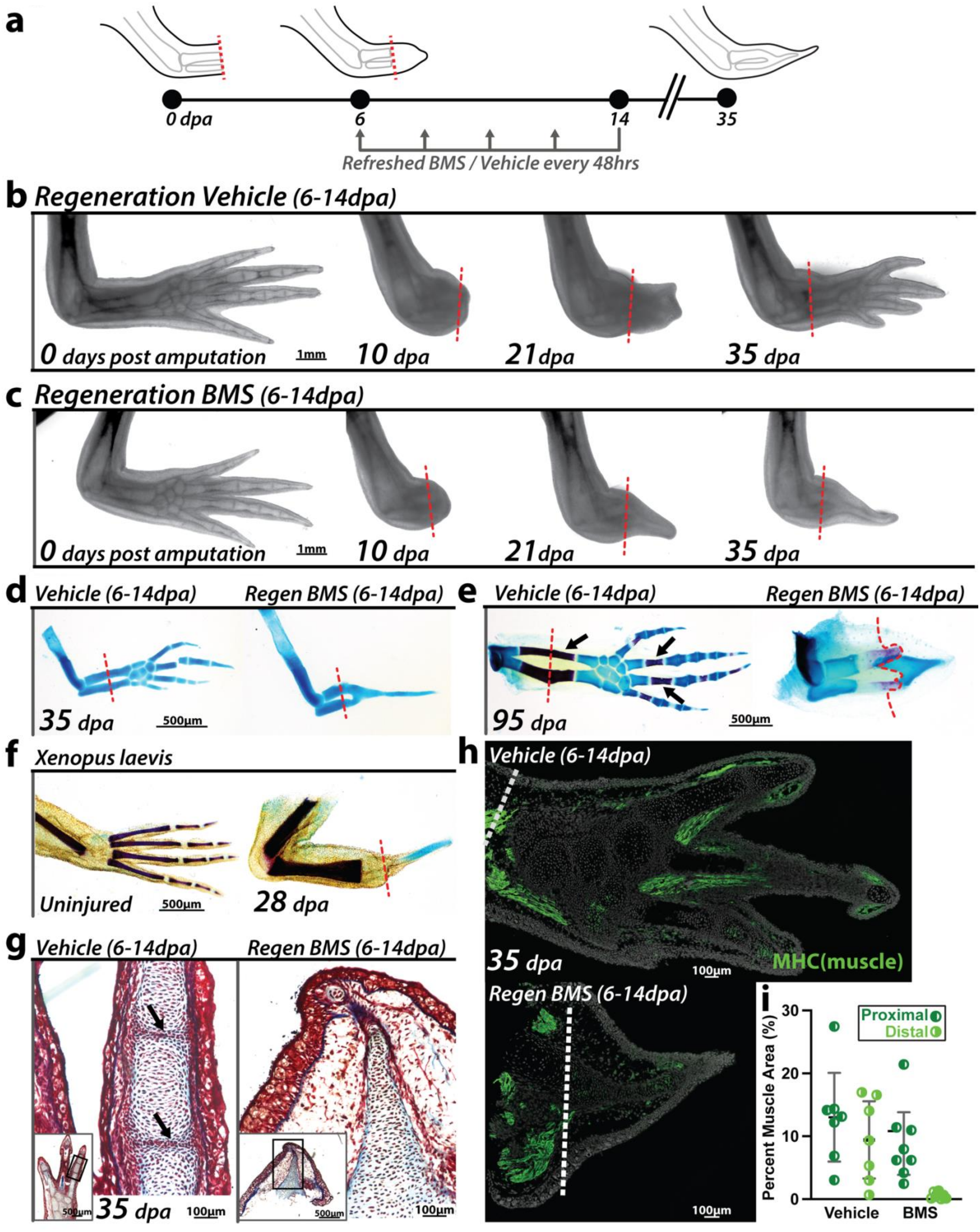
Sonic hedgehog (Shh) signaling inhibition with BMS-833923 causes “spike” formation during limb regeneration. **(a)** Mid-zeugopod amputations are treated at 6 days post amputation (dpa) with immersion in BMS-833923 (BMS) or vehicle control (ethanol) for 8 days with drug changes every 48 hours. After treatment, regeneration continues until 35dpa. **(b)** Axolotls treated with vehicle (ethanol) (n= 44 limbs; scale bar =1 mm). **(c)** Axolotls treated with BMS from 6-14 dpa (n= 92 limbs; scale bar = 1 mm). **(d)** 35dpa treated limbs stained with Alcian blue (cartilage) and Alizarin red (calcified tissue) (vehicle n = 20 limbs; BMS n = 20 limbs; scale bar = 500 μm). **(e)** 95dpa treated limbs stained with Alcian blue (cartilage) and Alizarin red (calcified tissue). Arrows indicate Alizarin-positive calcified skeletal elements (vehicle n = 8 limbs, BMS n = 4 limbs; scale bar = 500 μm). **(f)** Postmetamorphic *Xenopus laevis* froglet unamputated limbs (left) or 28 day post amputation (right) stained with Alician blue and Alizarin red (n = 3 limbs; scale bar = 500 μm). **(g)** Masson’s trichrome staining of vehicle or BMS-treated 35 dpa regenerates (n = 3; scale bar = 100 μm, inset = 500μm). **(h)** MHC (myosin heavy chain) immunofluorescence (green) with DAPI (grey) of vehicle (top) or BMS-treated (bottom) 35 dpa regenerates (scale bar = 100μm). **(i)** Percent area of MHC+ fluorescence proximal (dark green) or distal (right, light green) relative to non-epidermal DAPI area (see Methods) in 35 dpa regenerates from images in (h) (Regeneration BMS n = 5, vehicle n=4).

**Figure 2.**
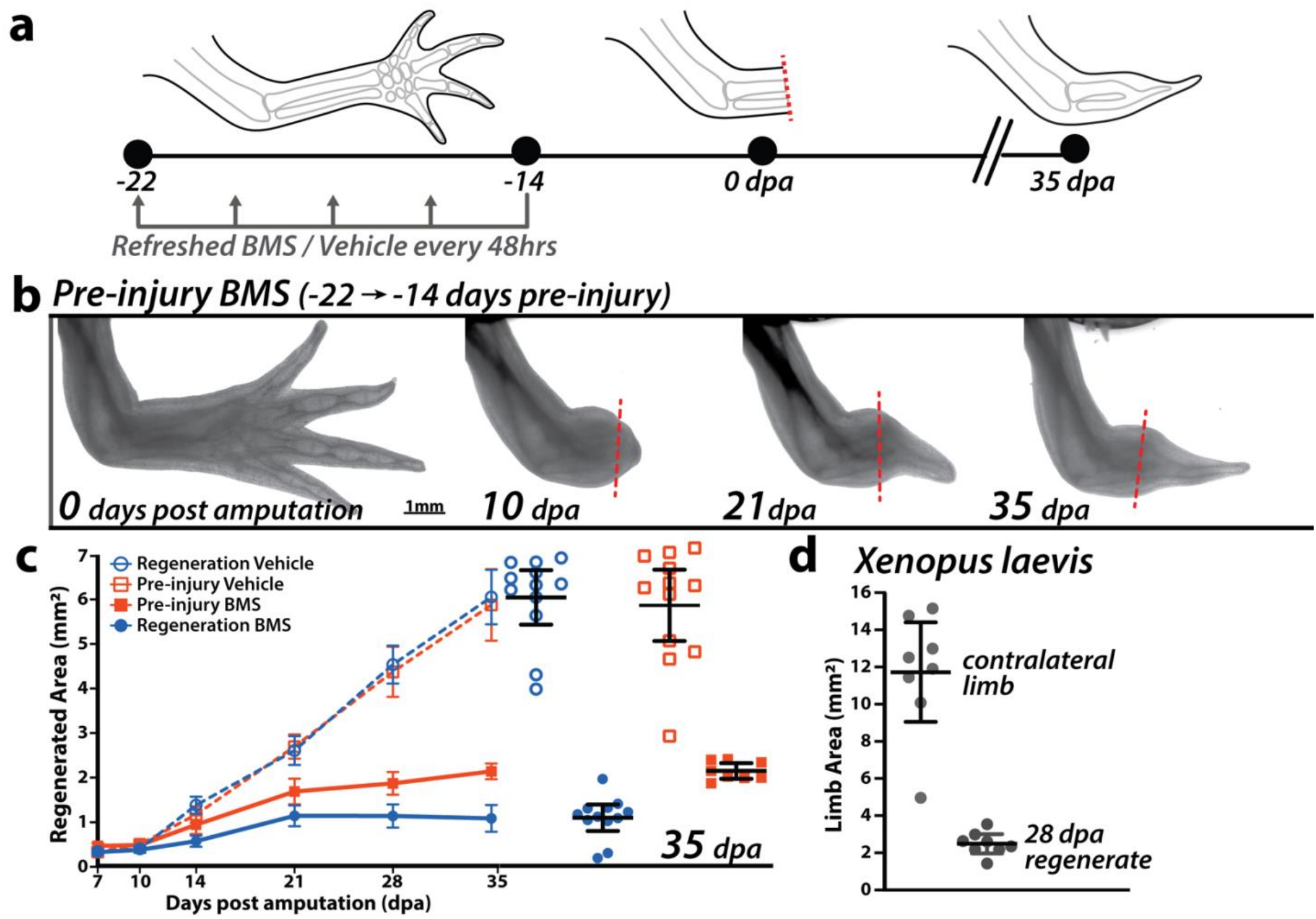
BMS-833923 treatment of homeostatic limb tissue prior to injury causes loss of regenerative competency. **(a)** Axolotls are treated with either vehicle (ethanol) or BMS-833923 starting from 22 days prior to amputation for 8 days with 48 hour solution refreshes. Animals are returned to holding solution for two weeks before mid-zeugopod forelimb amputation. **(b)** Limbs treated with BMS pre-injury (-22 → -14 dpa) (n = 20 limbs; scale bar = 1 mm). **(c)** Regenerated area from 7-35 days post amputation (left), with final regenerate areas at 35 dpa (right) (n = 12). **(d)** Area of *Xenopus laevis* 28 dpa regenerate and unamputated forelimbs from a similar proximal-distal plane (n = 8).

### BMS-induced axolotl spikes and *Xenopus* froglet spikes share morphological characteristics

The BMS phenotype closely resembled the spike that forms during *Xenopus* froglet limb regeneration (Supplementary Fig. 3). The *Xenopus* spike has well-documented anatomical hallmarks: it is composed of cartilage without calcified bone (Dent, 1962; Goss and Holt, 1992; Tassava, 2004), its skeletal elements are unsegmented (Satoh et al., 2005b), and it lacks muscle (Satoh et al., 2005a). We therefore tested whether axolotl spikes share these features.

We first examined the tissue composition of the spike using Alcian blue and Alizarin red staining, which mark cartilage/connective tissue (blue) and calcified tissue (red), respectively. The spike showed no Alizarin staining at 35 dpa, indicating that it lacked calcified bone (Fig. 1d). At 95 dpa, spikes still lacked calcified bone, whereas tissue proximal to the amputation plane stained strongly, serving as an internal control (Fig. 1e). In contrast, vehicle controls had calcified phalanges in the autopod (Fig. 1e). Distal to the amputation plane, the spike consisted primarily of cartilage and stained only with Alcian blue (Fig. 1d, 1e). The lack of calcified tissue in BMS-generated spikes matches the staining pattern of *Xenopus* limbs processed with the same Alcian/Alizarin protocol (Fig. 1f). Masson’s trichrome staining confirmed that the spike lacked joints and segmentation distal to the amputation plane, and the aniline blue (collagen) component stained the condensed spike matrix (Fig. 1g).

To determine whether the spike contained muscle, we performed immunofluorescence for myosin heavy chain (MHC). In BMS-treated limbs, MHC+ cells were sharply restricted to the proximal limb, with few detectable distal to the amputation plane (Fig. 1h, 1i). In vehicle controls, MHC+ cells were present both proximal and distal to the amputation plane, including within the digits of the autopod (Fig. 1h, 1i). Thus, like *Xenopus* spikes, BMS-induced axolotl spikes are unsegmented, cartilaginous skeletal elements that lack muscle.

### BMS-833923 treatment of homeostatic limb tissue before amputation causes loss of regenerative competency

We next asked whether Shh responsiveness is required only after amputation, or whether uninjured tissue also maintains a level of Shh responsiveness that is needed for subsequent regeneration. Although we and others have been unable to detect *Shh* mRNA in uninjured limbs (data not shown; Imokawa and Yoshizato, 1997; Nacu et al., 2016; Torok et al., 1999), we hypothesized that maintenance of Shh pathway components, or ligand-independent signaling (Briscoe and Thérond, 2013; Kapeni et al., 2025), might prime the limb to respond to SHH during regeneration. To test this, we treated uninjured limbs with BMS for 8 days and then returned animals to untreated holding solution for two weeks before amputation (Fig. 2a). Surprisingly, limbs treated before injury followed the same progression toward spike formation as limbs treated during regeneration (6–14 dpa), with all pre-injury limbs (20/20) regenerating spikes indistinguishable from those treated after amputation (Fig. 2b, Supplementary Fig. 2b). Pre-injury BMS also significantly reduced regenerate area compared with pre-injury vehicle treatment, and all BMS conditions showed reductions in regenerate area similar to those seen in *Xenopus* spikes (Fig. 2c, 2d).

### Pre-injury- and regeneration-generated spikes show different outcomes after re-amputation

Because BMS pre-injury treatment caused a loss of regenerative competency that persisted weeks after drug removal, we next asked whether re-amputating BMS-generated spikes would restore normal regeneration. Limb regeneration is typically robust to pharmacological inhibition: regeneration resumes once the inhibitory condition is removed, or normal patterning is restored after a subsequent re-amputation (Barrett et al., 2026; Currie et al., 2016; Godwin et al., 2013). To assess long-term regenerative competency, we re-amputated BMS-treated limbs ∼1 mm proximal to the original amputation plane at 35 dpa, by which point vehicle controls had formed all four digits (Fig. 3a). Limbs that had been treated with BMS during regeneration again failed to regenerate, producing a more severe spike than the first amputation (Fig. 3b); secondary outgrowths were on average 66% shorter than the original spikes (Fig. 3c). Masson’s trichrome staining revealed dense, layered collagen that persisted through 55 days post re-amputation. This thickened collagen layer encased the stump bone and the remaining stump skeletal muscle, with little distal outgrowth (Fig. 3d). In contrast, spikes generated by BMS pre-injury regenerated normally after proximal re-amputation (Fig. 3b). This pattern held through subsequent re-amputations: limbs treated during the blastema stage never patterned autopod skeleton (4/4 limbs), whereas pre-injury limbs were rescued and regenerated normally (8/8 limbs pre-injury BMS, 8/8 limbs vehicle control). Approximately 35 or more days had elapsed since BMS exposure at the time of the second amputation, making it unlikely that residual drug was sustaining Shh inhibition. Together, these data suggest a critical window during regeneration in which BMS can induce a permanent loss of regenerative competency, distinct from the temporary loss caused by pre-injury BMS treatment.

**Figure 3.**
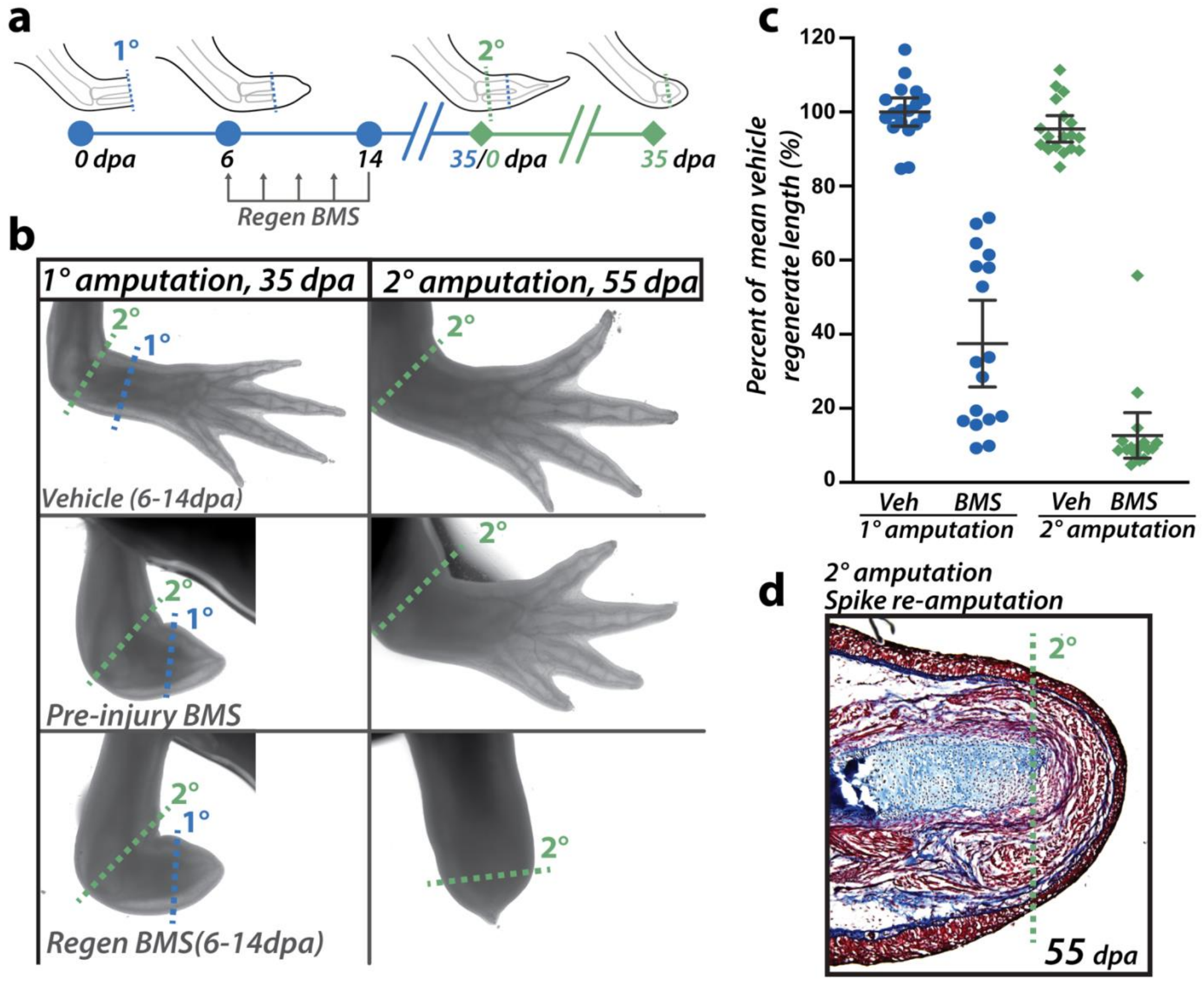
Pre-injury and regeneration BMS spikes show different outcomes after re-amputation. **(a)** Regeneration Vehicle/BMS or Pre-injury Vehicle/BMS limbs were allowed to regenerate until at least 35dpa (denoted as 1°, blue) before re-amputation proximal to the initial amputation plane (denoted as 2°, green). **(b)** Limbs at 35 dpa following primary amputation (1°, blue dashed line, left) and 55 dpa following secondary (2°, green dashed line, right) in either regeneration vehicle-treated (top, n = 8 limbs), pre-injury BMS (middle, n = 8), and regeneration BMS (bottom, n = 8). Scale bar = 1 mm. **(c)** Regenerated limb length as a percentage of the mean value for the vehicle-treated primary amputation length. All samples are derived from regeneration vehicle/BMS treatment (n = 17 limbs from five re-amputation experiments). **(d)** Masson’s trichome staining of 55 dpa spike re-amputation. 2° secondary amputation plane in green.

### Transcriptomic analysis reveals shared features among BMS spike paradigms and a distinct gene expression profile in re-amputated spikes

To identify transcriptional changes that might explain how BMS treatment alters regeneration, we performed bulk RNA sequencing on 10 dpa “mid-bud” blastemas, together with ∼1 mm of adjacent stump tissue, from three BMS paradigms: blastema treatment from 6 dpa until collection, pre-injury treatment before amputation, and re-amputation of fully regenerated spikes generated by blastema treatment from 6-14 dpa. Each paradigm had a matched vehicle control (Fig. 4a). Each BMS paradigm yielded significant differentially expressed genes (DEGs; padj < 0.05, |log2 fold change| > 1): 26 after pre-injury (8 up/18 down), 55 after BMS blastema treatment (44 up/11 down), and 136 after spike re-amputation (91 up/45 down) (Supplementary Fig. 4a, 4c). Clustering of all significant DEGs (padj < 0.05) in each paradigm revealed a coordinated decrease in hedgehog target gene expression (Fig. 4b, 4c). The downstream Shh target genes *Gli1, Ptch1, Ptch2, Frem1*, and *Grem1* were significantly downregulated in all three paradigms, and *Hhip* was significantly reduced in regeneration BMS and spike re-amputation (Fig. 4c, Supplementary Fig. 5, 6c). Shh signaling components *Gli2, Gli3, Smo*, *Sufu*, *Disp1*, and *Hand2* showed no significant change (Fig. 4d). *Shh* transcripts were below the detection threshold of 1 transcript per million (TPM) in all samples, although raw reads (0-37 reads per library) were detected in all but two vehicle control samples. Additional DEGs shared among all three conditions (padj < 0.05, |log2 fold change| > 0.5) included the tight junction gene *Cldn5* and cytokine *Il11*, with more modest expression changes for shared genes *Igfbp3, Tgfb1, Vwce, Shd,* and *Hgf* (Fig. 4c, Supplementary Fig. 4a, 4b, 5). The Wnt/β-catenin signaling negative regulator *Kremen2* was the only upregulated gene shared by all BMS paradigms (Fig. 4c).

**Figure 4.**
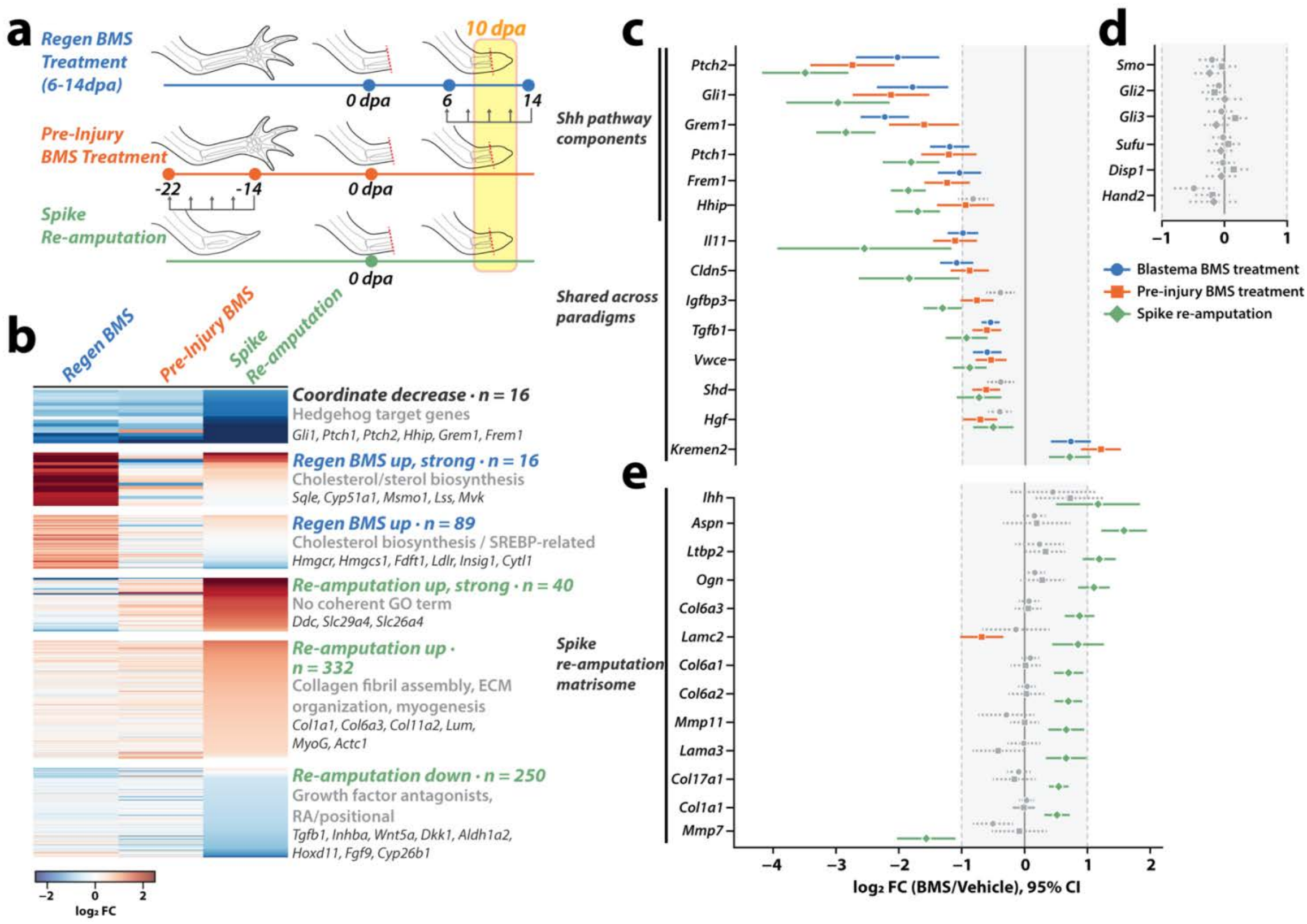
Transcriptomic analysis reveals shared features among BMS spike paradigms and a distinct gene expression profile in re-amputated spikes. **(a)** Limb tissue was collected at 10 days post amputation (dpa, orange box) for three BMS paradigms with vehicle controls: a regeneration BMS treatment (6-10 dpa), pre-injury BMS treatment (-22 → -14 days pre-amputation), and spike re-amputation. Collection was performed in triplicate, with six limbs from three animals per replicate (54 animals and 108 limbs in total). **(b)** Genes significant in at least one paradigm (padj <0.05, |log2 fold change| >0.5, n = 743) were grouped by k-means clustering (k = 6) by their unscaled log_2_FC across the three paradigms. Cluster names were annotated by top over-represented Gene Ontology (GO) term (Benjamini–Hochberg FDR < 0.05) with example genes named. **(c)** Differentially expressed genes shared across all three conditions (|log2 fold change| >0.5). Dashed grey lines indicate padj value > 0.05. Points show DESeq2 log_2_FC (BMS/vehicle); bars represent 95% confidence interval (±1.96xSE). **(d)** Hedgehog signaling components not differentially expressed relative to vehicle controls (padj > 0.05, |log2 fold change| < 0.5). **(e)** Matrisome-related genes primarily differentially expressed in spike re-amputations (padj <0.05, |log2 fold change| >0.5). Dashed grey lines indicate padj value > 0.05. Points show DESeq2 log_2_FC (BMS/vehicle); bars represent 95% confidence interval (±1.96xSE).

**Figure 5.**
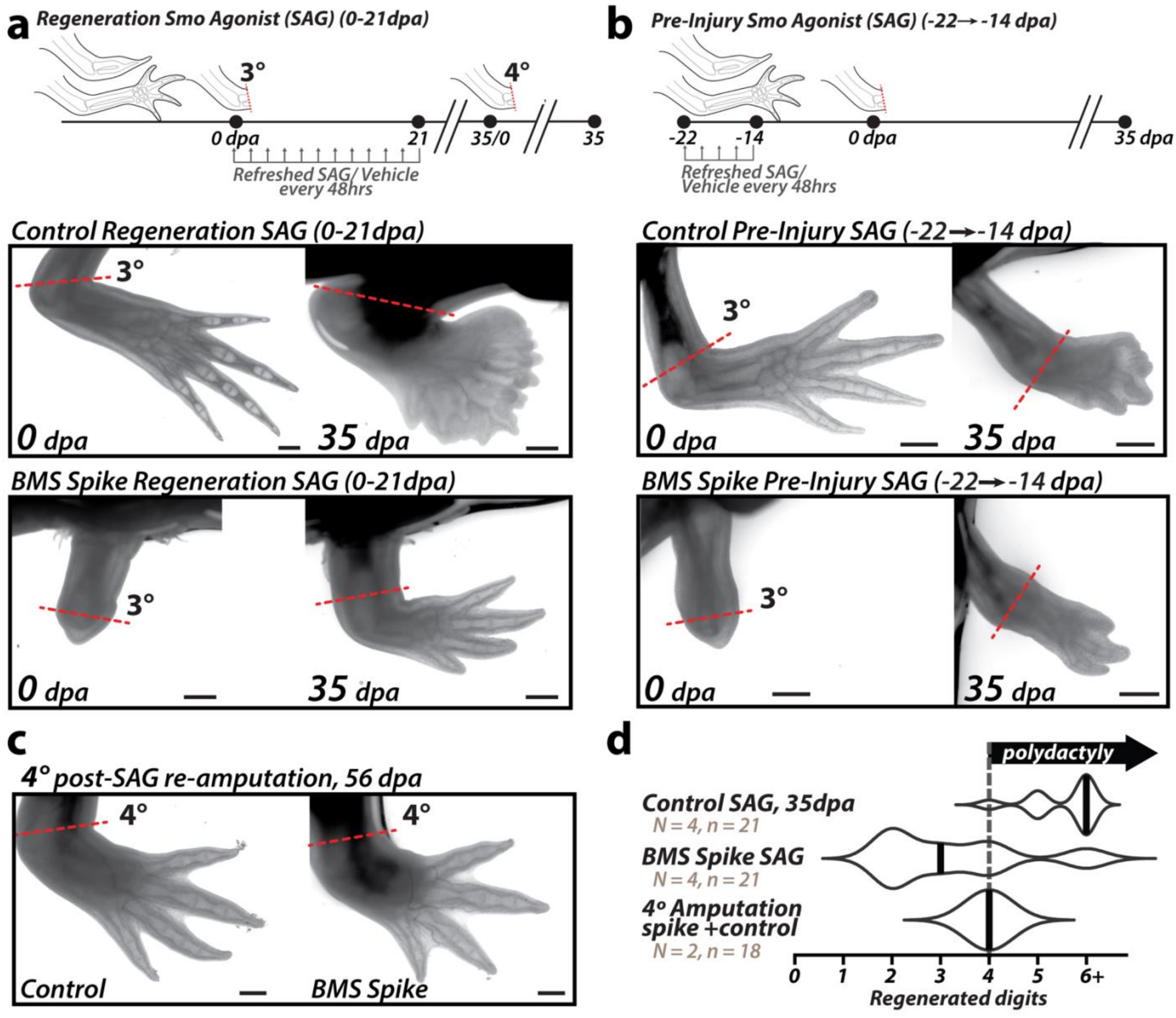
Smoothened agonist (SAG) treatment durably rescues BMS-generated spikes. **(a)** BMS-generated and re-amputated spikes or control limbs were amputated a third time (3°) and treated with Smoothened agonist (SAG) for 21 days with final assessment of phenotype after 35dpa. A fourth amputation (4°) was performed after 35 dpa, at least 14 days post SAG. SAG-treated control limbs (top) just prior to amputation (0 dpa) and polydactylous regenerates at 35 dpa (n = 17 limbs). BMS-generated and re-amputated spikes just prior to a third amputation (0 dpa, bottom left) and post-SAG treatment at 35 dpa with rescued skeletal regeneration (bottom right, n = 19 limbs). **(b)** BMS-generated and re-amputated spikes or control limbs were treated with SAG for 8 days, two weeks prior to a third amputation (3°, -22 → -14 days pre-amputation) with final assessment of phenotype after 35dpa. SAG-treated control limbs (top) just prior to amputation (0 dpa) and polydactylous regenerates at 35 dpa (n = 4 limbs). BMS-generated and re-amputated spikes two weeks following SAG treatment just prior to a third amputation (0 dpa, bottom left) and at 35 dpa with rescued skeletal regeneration (bottom right, n = 2 limbs). **(c)** 56 dpa following fourth amputation (4°) at least 14 days post-SAG treatment in either control limbs (left, n = 11) or rescued BMS spikes (right, n = 7). **(d)** Outcome of digit patterning in SAG-treated control limbs (median = 6+ digits, n = 21), re-amputated BMS spikes treated with SAG 0-21 dpa (3°, median = 3 digits, n = 21), and both control and spikes following a fourth post-SAG amputation (4°, median = 4 digits, control n = 11, spike n = 7). Red lines indicate amputation plane, scale bar = 1 mm.

Notably, Gene Ontology (GO) enrichment analysis identified a cluster of upregulated DEGs associated with cholesterol biosynthetic process (GO:0006695) in blastemas actively exposed to BMS (regeneration BMS); this cluster included the genes with the highest log fold change across all conditions (Supplementary Fig. 4a, 4e). Because regeneration BMS was the only condition under active drug treatment at the time of collection, we wondered whether these DEGs respond directly to the presence of BMS. Animals in the pre-injury and spike re-amputation conditions had been removed from BMS for 24 days and 31 days before collection, respectively, and did not show upregulation of cholesterol biosynthesis genes (Fig. 4b, Supplementary Fig. 4a, 4d, 4f, 6d). To test whether these cholesterol biosynthetic genes respond directly to BMS, we performed bulk RNA sequencing on uninjured forearm limb tissue from animals treated with either BMS or a vehicle control for 24 hours (Supplementary Fig. 6a). From this analysis we saw 61 DEGs (41 up/20 down, padj < 0.05, |log2 fold change| > 1) after just 24hrs of treatment with BMS (Supplementary Fig. 6b). The same cholesterol homeostasis genes (*Sqle, Cyp51a1, Msmo1, Lss, Ldlr, Dhcr24*) that were upregulated in BMS-treated blastemas were also upregulated when uninjured limbs were treated with BMS for 24 hours, suggesting that cholesterol biosynthesis genes respond rapidly to SMO inhibition in both homeostatic and regenerating tissue (Supplementary Fig. 6d).

**Figure 6.**
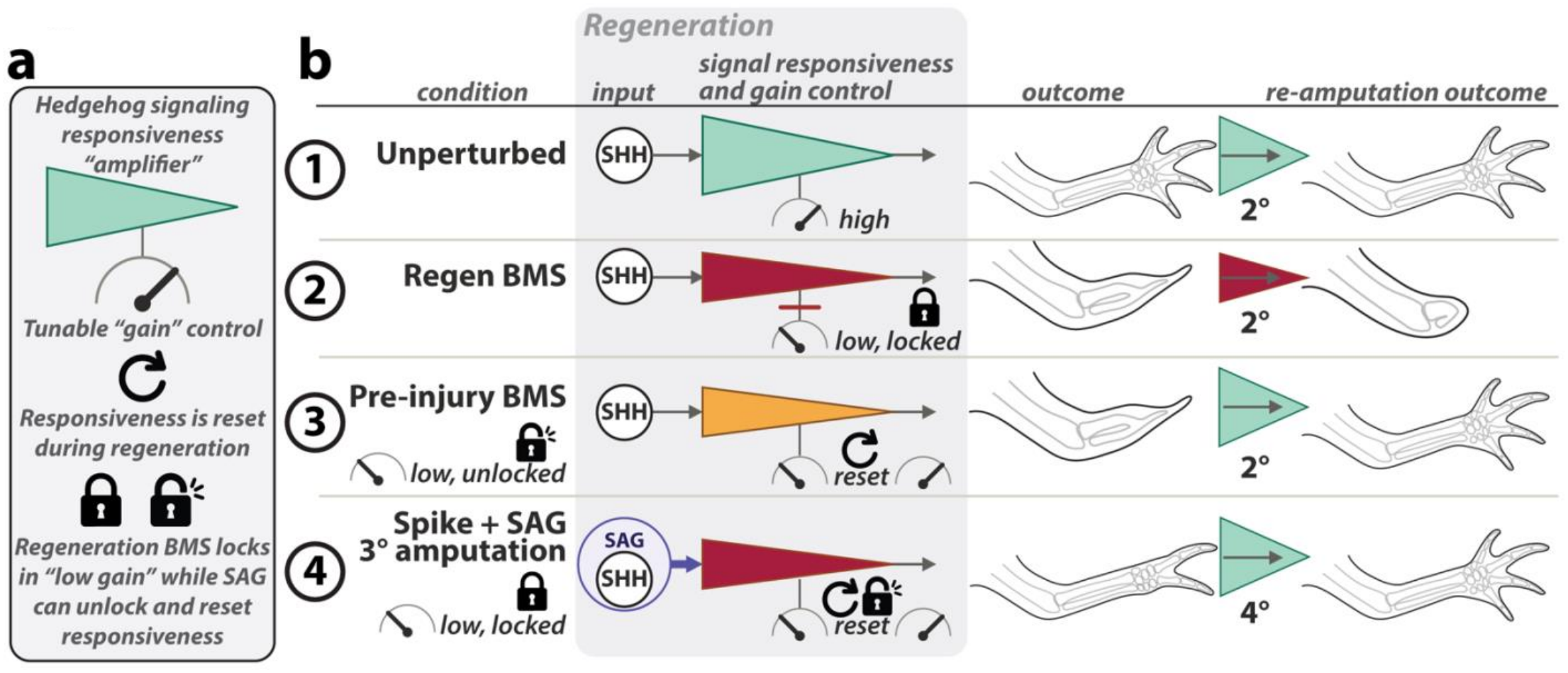
A gain-control model of Shh responsiveness during limb regeneration. **(a)** Shh responsiveness acts as an amplifier (green triangle) with tunable “gain” control (dial) that can determine the response to SHH ligand and regenerative outcome. Responsiveness gain levels can be reset or rewritten (looping arrow) but can become locked by Regeneration BMS treatment (padlock). **(b)** Under normal conditions **(1)**, gain is set at high, regeneration-permissive levels. Treatment of regenerating tissue with BMS-833923 **(2)** lowers the setting and locks any reset of the gain, resulting in a durable loss of regenerative competency after re-amputation. In contrast, pre-injury treatment with BMS **(3)** lowers the gain setting but leaves it rewritable, producing a spike whose gain is reset to high levels and can therefore recover after re-amputation. SAG treatment **(4)** supplies a larger Shh signaling input despite low gain levels, yielding the partial digit recovery while also rewriting the gain setting. Upon final amputation **(4, right)**, these partially recovered limbs have both normal input and the responsiveness needed to pattern the correct number of digits.

Spike re-amputation was the most transcriptionally distinct condition, with the most DEGs (136 LogFC >1, 574 LogFC >0.5), of which 126 (LogFC >1) or 536 (LogFC>0.5)were not shared with the other paradigms (Fig. 4b, Supplementary Fig. 4b, 4c). Spike re-amputation DEGs were enriched for collagen and extracellular matrix organization, and included downregulated growth factor antagonists (Fig. 4b, 4e). Gene Ontology (GO) analysis of the top up- and downregulated DEGs identified BMP signaling pathway (GO:0030510; upregulated) and osteoblast differentiation (GO:0001649; downregulated) as the main enriched biological processes after re-amputation (Supplementary Fig. 4f). Within the matrisome, re-amputation showed a group of significantly changed genes that were not significantly altered in the other two conditions (Fig. 4e). These included multiple collagens (*Col1a1, Col6a1-3, Col17a1*), laminins (*Lamc2, Lama3*), matrix metalloproteinases (*Mmp7, Mmp11*) and other extracellular matrix proteins (*Aspn, Ltbp2, Ogn*) (Fig. 4e). Because Masson’s trichrome staining also showed collagen deposition in re-amputated spikes (Fig. 3d), we examined expression of all collagen genes and found sixteen collagens significantly upregulated in re-amputated spikes relative to vehicle controls, of which fourteen showed no significant change in pre-injury or regeneration BMS treatments (Supplementary Fig. 7). Together, the unique transcriptional signature (Fig. 4b, 4e), fibrotic-like collagen deposition (Fig. 3d), and progressively worsening phenotype (Fig. 3c) suggest that re-amputated spikes are diverted to a non-regenerative fate that differs markedly from normal blastema-based regeneration and from spikes generated after the initial amputation.

### Smoothened agonist (SAG) treatment durably rescues BMS-generated spikes

Having found that BMS regeneration treatment caused a lasting loss of regenerative competency, we asked whether normal regeneration could be restored by reciprocal overactivation of the Shh pathway with the Smoothened agonist SAG (Chen et al., 2002). We tested SAG treatment in two regimes that mirror our BMS treatments during regeneration and prior to injury (Fig. 5a, 5b). Immediately after amputation, we treated re-amputated BMS spikes (now experiencing a third amputation) and control limbs with no prior BMS exposure with SAG for 21 days (Fig. 5a). At 35 dpa (14 days after SAG treatment ended), control limbs had developed minor polydactyly (4/17, one additional digit or minor digit branching) or severe polydactyly (13/17, defined as 6+ digits), a phenotype commonly associated with Shh pathway gain-of-function (Fig. 5a, 5d, Supplementary Fig. 8a, 8b) (Litingtung et al., 2002; Nacu et al., 2016). Strikingly, all SAG-treated BMS spikes recovered skeletal patterning, regenerating 2-3 patterned digits (12/19), 4 digits (4/19), or severe polydactyly (3/19) (Fig. 5a, 5d, Supplementary Fig. 8a, 8b).

For pre-injury SAG treatment, we followed the same schedule as for pre-injury BMS: animals with regenerated BMS spikes were immersed in SAG for 8 days and then returned to untreated holding solution for two weeks before amputation. At 35 dpa (49 days after SAG treatment ended), control limbs had either normal patterning (2/4) or minor polydactyly (2/4). As with BMS spike limbs treated after amputation, BMS spike limbs treated with SAG before injury recovered autopod skeletal patterning with either 3 (1/2) or 4 (1/2) digits.

Once the SAG-treated limbs had fully regenerated (at least 35 dpa), we performed a final amputation without drug treatment to test whether the restored regenerative competency was stable. Both polydactylous control limbs (11/11) and rescued BMS limbs (7/7) regenerated normal four-digit limbs. These data indicate that although BMS blastema treatment durably abolishes regenerative competency, competency can be restored by SAG, establishing an assay for switching between regenerative and non-regenerative outcomes within the same tissue.

## Discussion

Axolotls are exemplary models for investigating limb regeneration, an ability they retain throughout life and that recovers robustly from experimental or pharmacological perturbations. Our work, however, demonstrates that this capacity is not immutable. Shh inhibition by BMS-833923 either during regeneration or weeks before injury alters the transcriptional landscape of regenerating limbs, resulting in a reproducible spike phenotype. Although these spikes are morphologically indistinguishable, their outcomes differ: pre-injury spikes recover after secondary amputation, whereas spikes from BMS-treated blastemas show a durable and progressively worsening block to future regeneration. This loss of function can be rescued by reactivating Shh pathway signaling with SAG, with rescued spikes recovering digit patterning that is overall more modest than that of polydactylous control limbs.

These data point toward a model in which Shh responsiveness acts as an amplifier with tunable “gain” control that determines regenerative outcome (Fig. 6a). Responsiveness levels can be rewritten or reset during regeneration, making the process robust over successive amputations. Under normal conditions, gain is set at high, regeneration-permissive levels (Fig. 6b-1), but treatment of regenerating tissue with BMS-833923 lowers the setting and blocks any reset of the gain, resulting in a durable loss of regenerative competency after re-amputation (Fig. 6b-2). In contrast, pre-injury treatment with BMS lowers the gain setting but leaves it rewritable, producing a spike whose gain is reset to high levels and can therefore recover after re-amputation (Fig. 6b-3). SAG treatment supplies a larger Shh signaling input despite low gain levels, yielding the partial digit recovery while also rewriting the gain setting (Fig. 6b-4). Upon final amputation, these partially recovered limbs have both normal input and the responsiveness needed to pattern the correct number of digits.

The precise mechanisms underlying how Shh responsiveness is maintained and tuned remain unclear; however, an important finding of this study is that this tuned response must be maintained in homeostatic tissue. Several potential mechanisms could contribute. One possibility is that low levels of SHH ligand keep the system “primed” in homeostatic tissue. Non-canonical hedgehog signaling directly via Smoothened could also act to maintain pathway integrity for canonical Shh signaling during regeneration (Pandit and Ogden, 2017). Alternatively, responsiveness could reflect a stable epigenetic state (Tada et al., 2023; Yakushiji et al., 2007) reinforced in uninjured tissue, similar to the state proposed to delineate posterior SHH-producing cells, which is mediated by *Hand2* expression (Otsuki et al., 2025). We saw no change in *Hand2* expression in any condition, suggesting that BMS-altered Shh responsiveness is complementary to, but distinct from, a *Hand2* “posterior identity”.

The reduced sensitivity to Shh signaling induced by BMS may reflect impaired maintenance of cellular machinery necessary for robust Shh signaling. A large proportion of DEGs in the regeneration BMS condition were related to cholesterol/sterol biosynthesis, and the same genes responded in uninjured limbs treated with BMS for 24 hours (Supplementary Fig. 6b, 6d). The Shh signaling pathway is influenced by sterols at multiple levels, acting on both the sending and the receiving cell. Shh ligands can carry both palmitic acid (Pepinsky et al., 1998) and cholesterol moieties (Porter et al., 1996) which require Dispatched for cell surface release (Burke et al., 1999). In receiving cells, cholesterol both binds and covalently modifies SMO, with the amount and accessibility of membrane cholesterol dictating the downstream response (Byrne et al., 2016; Deshpande et al., 2019; Huang et al., 2016; Kinnebrew et al., 2019; Luchetti et al., 2016). Mouse models have also shown a hedgehog-mediated feedback loop between sterol biogenesis and differentiation in chondrocytes, which could contribute to the skeletal growth defects we observe in BMS-generated spikes and their re-amputations (Tsushima et al., 2018). We hypothesize that pre-injury and spike re-amputation conditions may experience changes in cholesterol/sterol biogenesis at the time of BMS treatment that have a lasting effect long after transcriptional changes subside, which would explain why we do not observe cholesterol biosynthetic gene upregulation in those conditions (Supplementary Fig. 6d). Dynamic changes to lipid biosynthesis and composition are a conserved feature of regeneration (Kübler et al., 2024), and future lipid profiling will be needed to test whether sterol availability is a tunable aspect of Shh responsiveness.

This work has several limitations. Global pharmacological inhibition may produce off-target effects in multiple tissues, including systemically outside of the limb. The persistence of regenerative failures long after drug removal in the pre-injury and spike re-amputation conditions argue against this, but tissue-specific inhibition will be needed to confirm. It is also possible that tissues outside the limb respond to SHH and are required for limb regeneration, as suggested by previous work showing organism-wide responses to limb amputation (Johnson et al., 2018; Payzin-Dogru et al., 2025). We also cannot rule out that BMS inhibits signaling downstream of both *Shh* and Indian hedgehog (*Ihh*). Both ligands signal through SMO, the target of BMS. Consistent with this possibility, we observed upregulation of *Ihh* across conditions, which reached significance in spike re-amputations (Fig. 4e). Dual suppression may act synergistically to cause the loss of regenerative potential or, at the very least, the unsegmented spike phenotype. Future work will be needed to selectively target Shh versus Ihh signaling.

The BMS-induced spike shares many morphological features with post-metamorphic *Xenopus* spikes, suggesting possible shared mechanisms underlying their overlapping phenotypes. Although initial transcriptomic comparisons between BMS-treated regeneration and hypomorphic limb regeneration showed some concordance with BMS-specific DEGs (data not shown), future work will be critical to functionally test whether any underlying mechanism is shared or whether the two species’ spikes represent a convergent phenotype. Together, the three BMS treatment paradigms allow us to dissect Shh responsiveness and downstream regenerative competency: pre-injury treatment defines a minimal set of transcriptional changes sufficient to produce a spike and reveals how responsiveness is reset; treatment during regeneration show how BMS establishes future regenerative failure; and spike re-amputation reveals what durable, yet rescueable, regenerative failure looks like. Overall, these paradigms establish a tractable system for moving axolotls between regenerative and non-regenerative outcomes.

## Acknowledgements

We would like to thank members of the Currie lab for advice, technical support, and critical feedback on the manuscript. We would like to thank the Wake Forest Biology Microscopic Imaging Core (RRID:SCR_021975) for access to and assistance with confocal and fluorescent stereoscope imaging. This work was supported by Wake Forest University institutional funding to JDC and the Eunice Kennedy Shriver National Institute of Child Health and Human Development (1R21HD119496-01). TGC was partially supported by the Wake Forest Biology Department Vecellio Research grant and Wente Research Fellowship through the Wake Forest University Graduate School. TGC and JEB were partially supported by funding from the Wake Forest Center for Molecular Signaling.

## Materials and Methods

### Animal Use

Axolotls (*Ambystoma mexicanum*) were raised and used in accordance with the Wake Forest University Institutional Animal Care and Use Committee. All experiments were performed in the leucistic (d/d) strain of axolotl. Larval axolotls ranging in size from 3.5-5.5 cm (snout to cloaca; 6– 9.5 cm snout to tail) were anesthetized by immersion in 0.007% Benzocaine (w/v) in holding water until cessation of movement. Amputations were performed at the level of the lower forelimb (zeugopod), bisecting the radius-ulna between the wrist and elbow. Subsequent amputations were made approximately 1 mm proximal to the previous amputation plane. Protruding skeletal elements were trimmed after amputation before returning animals to holding water for recovery. Limb regeneration was assessed at regular intervals by anesthetizing and imaging animals using a Zeiss V16 fluorescent stereo microscope.

Xenopus were obtained from the National Xenopus Resource (Horb et al., 2019). Experiments utilizing *Xenopus laevis* were performed in accordance with the Marine Biological Laboratory’s Institutional Animal Care and Use Committee, following normal husbandry requirements (McNamara et al., 2018; Shaidani et al., 2020). All froglets used for experiments were wild-type (Xla.wildtype 1NXR ) at developmental stage NF66 (Nieuwkoop and Faber, 1994; Zahn et al., 2022) housed at 25-26°C. Animals were unsexed and measured 1-3 cm from snout to vent. Froglets were submerged in tricaine methanesulfonate (MS-222) 0.05% (w/v) buffered to pH 7.0–7.5 for anesthetization. A transection through the distal forelimb zeugopod was performed with a No. 10 scalpel blade (Suzuki et al., 2006; Tada et al., 2023). Fresh blades were used for each animal to ensure a smooth bisection of the radius and ulna. Amputations were performed on consecutive days to serve as biological replicates. Animals recovered from amputation overnight in sterile 0.1x MMR before being returned to an automated aquatics system.

### Drug Treatment

Pharmacological treatment with BMS-833923 (Cayman or Ambeed) was performed by immersing 3.5-4.5 cm (snout to cloaca, 6-7.5 cm snout to tail) animals in drug solubilized in holding water (20% Holtfreter’s Solution). Stock aliquots of 5mg/ml BMS dissolved in ethanol were prepared as previously described (Purushothaman et al., 2022). Stock BMS was added to actively stirring holding water at a dilution of 15 µL per 50 mL of Holtfreter’s solution for all limb amputation experiments. Vehicle (ethanol)- and BMS-treated animals were housed in low light conditions during treatment with both solutions changed every 48 hours. Animals were returned to normal lighting after completion of treatment (8 days and 4 solution changes unless otherwise stated). Amputation treatments began at 6 days post amputation (dpa) and continued until 14 dpa at which point animals were returned to regular Holtfreter’s solution with regular water changes every 48 hours. Pre-injury BMS experiments treated animals for 8 days, starting 22 days prior to amputation. After 8 days of treatment (two weeks before amputation), animals were returned to untreated holding water. Secondary amputations of BMS-generated spikes occurred no earlier than 35 days post primary amputation, a time point at which all vehicle control animals had regenerated fully-patterned digits. Smoothened agonist (SAG) (Cayman) was dissolved in ethanol to a 1 mM stock solution and diluted to a working concentration of 40 nM in 20% Holtfreter’s solution for treatment. Animals were anesthetized, amputated, and immediately placed in SAG or ethanol control solutions to recover. Animals were kept in the dark with water changed every 48 hours for 3 weeks of treatment. Animals were then returned to regular holding conditions. Pre-injury SAG treatments were performed along a similar timeline as BMS pre-injury treatments.

### Histology and Immunohistochemistry

Samples were processed using a protocol adapted from Riquelme-Guzmán and Sandoval-Guzmán (2023). Samples were collected following limb amputation and fixed overnight in 10 % formaldehyde 4°C with rotation. Fixation of whole froglets was essentially the same as axolotls with overnight fixation in 10% formalin (v/v) in PBS. Tissue was washed 3 times in PBS for 10 minutes per wash before being progressively passed through 25%, 50%, and 70% ethanol for 20 minutes each. Samples were stored in fresh 70% ethanol at -20°C prior to staining. The tissue was then incubated with Alcian solution overnight at room temperature. Alcian solution was composed of 0.0001% (w/v) Alcian Blue 8GX (Thermo Scientific) in 60% ethanol and 40% acetic acid, prepared no more than three weeks before use. Tissue was then rehydrated with 80%, 70%, 50%, and 25% ethanol for 20 minutes each, then washed in 1% Potassium hydroxide (KOH) for 30 minutes while rotating, repeating as needed to remove background staining. Larger tissue samples were washed in 1% (w/v) porcine pancreatic trypsin (Thermo Scientific) in 30% borax solution for 30 minutes prior to the KOH wash. Limbs were then incubated in Alizarin Red solution overnight and twice washed in 1% KOH for 30 minutes each wash. Alizarin Red solution was composed of Alizarin Red S sodium salt (Thermo Scientific) 0.0001% (w/v) in 1% KOH. If needed, additional 30-minute washes with fresh 1% KOH solution were used until background Alizarin was removed. Sample clearing was performed with a solution of 1% KOH and 20% glycerol overnight after which samples were dehydrated with 25%, 50%, 70%, 90%, and 100% ethanol for 20 minutes each. The final processing involved washes in increasing glycerol / ethanol ratios starting at 1:3, 1:1, and finally 3:1. Samples were stored in 100% glycerol at room temperature. All incubation or wash steps were performed while samples were rotating at room temperature unless otherwise noted.

For Masson’s trichrome staining, tissue was collected and fixed in 4% PFA at 4°C overnight. Limbs were then washed three times with PBS and stored in 30% sucrose at 4°C until samples sank. Tissue was then mounted in OCT (Tissue-Tek) and stored at -80°C until sectioning. Samples were cut to 16 µm sections onto SuperFrost Plus slides (Thermo Fisher) using a cryostat (Leica) and stored at -80° C. Slides were brought to room temperature and rehydrated with PBS before incubation with 4% PFA for ten minutes. Slides were then washed 3 times with PBS for 5 minutes each wash before a final 5-minute rinse in milliQ water. Slides were incubated with Bouin’s solution in plastic Coplin jars overnight at room temperature before proceeding with Polyscience Masson’s Trichrome Stain Kit according to the manufacturer’s protocol. Slides were mounted with Vectamount mounting medium and covered with cover glass before imaging.

For Immunofluorescence, cryosection slides were removed from -80° C and baked at 65° C for fifteen minutes prior to staining. Slides were washed three times with PBS for 5 minutes each before being washed for 15 minutes in PBS-Tween 0.1% (PBST). Slides were then incubated in a blocking solution composed of 5% powdered milk and 1.5% normal donkey serum in PBST for one hour at room temperature. After washing in PBS to remove blocking solution, slides were incubated overnight at 4°C with primary antibody diluted 1:100 in blocking solution. Slides were then washed with PBST three times for 5 minutes each before staining for an hour at room temperature with Donkey anti-mouse IgG Alexa Fluor 594 secondary antibody (Invitrogen) at a concentration of 1:500 in blocking solution. Slides were washed three times with PBS and then incubated with DAPI (1mg/ml) diluted 1:1000 in PBS. A final PBS wash was performed before mounting with ProLong Glass Antifade Mountant (Invitrogen). The primary antibody MF20 (MYH1) was procured from Developmental Studies Hybridoma Bank.

### RNA Sequencing

Tissue samples were collected from either uninjured mid zeugopod (for 24 hr uninjured BMS treatment) or 10 dpa blastemas with approximately 1 mm proximal to the amputation plane in 4.5-5.5 cm snout to cloaca axolotls (7.5-9.5 cm total length). Each sample consisted of both forelimbs from 3 animals (6 limbs) collected on the same day, with replicates collected on each of the following two days, for a total of 9 animals and 18 limbs per condition. With each of the eight conditions collected in triplicate, sampling included 72 animals and 144 limbs in total. Once dissected, tissue was immediately placed in NucleoZol (Macherey-Nagel) on ice and homogenized for five minutes at 1400 rpm using a bead homogenizer. RNA purification was performed using the Macherey-Nagel RNA purification kit according to the manufacturer’s protocol. Purified RNA was submitted to Azenta Life Sciences for library preparation and analysis. RNA-seq data were processed using the nf-core/rnaseq pipeline (v3.26.0) with STAR alignment. Reads were aligned to the axolotl (*Ambystoma mexicanum*) reference genome assembly UKY_AmexF1_1 (NCBI RefSeq accession GCF_040938575.1). Gene-level read counts were generated from STAR-aligned BAM files using featureCounts. Genes with fewer than 10 total raw counts across samples within each condition were removed before differential expression analysis. Differential gene expression analysis was performed separately for pre-injury BMS, regeneration BMS, spike re-amputation, and uninjured 24 hour BMS treatment conditions against their vehicle controls in R using DESeq2 (Love et al., 2014).

### Imaging

Limb regeneration was assessed at regular intervals after anesthetization of animals. Limbs were imaged in anesthetic holding water using a Zeiss V16 fluorescence stereo microscope under brightfield (BF) or relief contrast (RC) transmitted illumination. All images were taken at a standard zoom factor of 12.5X for limb regeneration time course imaging unless otherwise noted. The Zeiss 505 mono camera attachment for the V16 was used for all limb regeneration images. Exposure time was set automatically with manual adjustments to reduce glare from holding water. The Zeiss 706 color camera attachment for the V16 was used to image Masson’s trichrome-stained slides at zoom factors of 40X and 100X with a white balance applied prior to acquisition. All immunofluorescence images were acquired on a Zeiss LSM 880 confocal microscope with Airyscan. A Zeiss Stemi 305 microscope with Axiocam 212 color camera was used for imaging Alcian blue and Alizarin red-stained limbs. ZEN software was used during acquisition of all images, and CZI files were processed in Fiji (Schindelin et al., 2012).

### Statistical comparisons

MF20 immunofluorescence was quantified on maximum-intensity projections in Fiji. Images were split into individual channels and the MF20 channel was used for analysis. For each image, regions of interest (ROIs) were traced using the polygon tool proximal and distal to the amputation plane. Only mesenchyme was traced in each ROI; the epidermis, which lacks muscle, was excluded. For each image, the MF20 threshold was set at 25% of the intensity range between an MF20-negative and an MF20-positive region of the stump tissue proximal to the amputation plane. Autoflourescent DAPI + nuclei and small objects (<50µm²) were removed from the resulting mask. Within each ROI, the area of above-threshold MF20 pixels was measured as a percentage of the total ROI area, to account for varying sizes between stump and regenerate. Threshold masks were confirmed by manually checking against the raw images. Values of 1-2 sections per limb were averaged, giving one proximal and one distal value per limb (Regeneration BMS, n=5 limbs / vehicle n=4 limbs). All measurements were made on 35 dpa images.

Limb area was measured in Fiji on calibrated images, and values were converted from µm² to mm². For the area of regenerate, the polygon tool was used to trace the tissue that had projected past the amputation plane with a straight line used to cross between anterior and posterior portions of the limb. Brightness and contrast were adjusted to locate the amputation plane as needed. Total tissue distal to the amputation plane was measured in mm². Limbs from two independent drug-treatment replicates were pooled for regeneration BMS and vehicle-treated controls as well as pre-injury BMS and pre-injury vehicle-treated controls (n = 12 limbs). Measurements were independently repeated by an investigator blinded to the treatment group, and trends were consistent.

Re-amputation analysis was performed retrospectively on BMS-treated limbs for which images of original and later regenerates were available. Limbs were re-amputated 33 - 95 dpa after the original amputation, and the subsequent regeneration images were taken after regeneration was completed, 35 - 92 dpa after secondary amputation. Using the straight-line tool in Fiji, the limb was measured from the amputation plane to the most distal tip of the regenerate, where brightness and contrast were adjusted to locate the amputation plane as needed. Regenerate length was normalized to the mean regenerate length of control limbs after primary amputation within the same experimental cohort to adjust for limb size variability between animals.

### Figure Generation

Graphical representation of data was generated in R (v4.4.3) using RStudio. The tidyverse packages ggplot2, dplyr, tidyr, and readr (Wickham et al., 2019), along with UpSetR (Conway et al., 2017) were used, and final figures were assembled in Adobe Illustrator. Volcano plots and heatmaps of select gene panels were generated in ggplot2 from DESeq2 results. In heatmaps, tiles show the log2fold change and the Benjamini-Hochberg adjusted p-value (padj); genes were considered significant at padj < 0.05, |log2 fold change| > 0.5, with some comparisons using |log2 fold change| > 1. Overlapping DEGs were visualized as UpSet plots using UpSetR. GO enrichment analysis was performed with g:Profiler (Kolberg et al., 2023) using a custom axolotl GO annotation file (GMT), with upregulated and downregulated DEGs analyzed separately. GO terms were consolidated for figure generation with GOMCL, which clusters by Jaccard similarity (Wang et al., 2020). Clustered heatmaps were generated using Python 3.11.18 with pandas 2.3.3, scikit-learn 1.9.1, gseapy 1.3.2, and matplotlib 3.10.9. Forest plots were generated in R (v4.4.3) using ggplot2 and a custom webtool (https://currie-wfu.github.io/deseq-explorer/). Claude (Anthropic) was used to refine the authors’ writing and assist with debugging code for figure generation; all analysis outputs were verified by the authors.

