## Supplemental Figures 1-8 for "Sustained loss of regenerative competency in axolotl limbs following hedgehog signaling inhibition"

### Supp Fig. 1

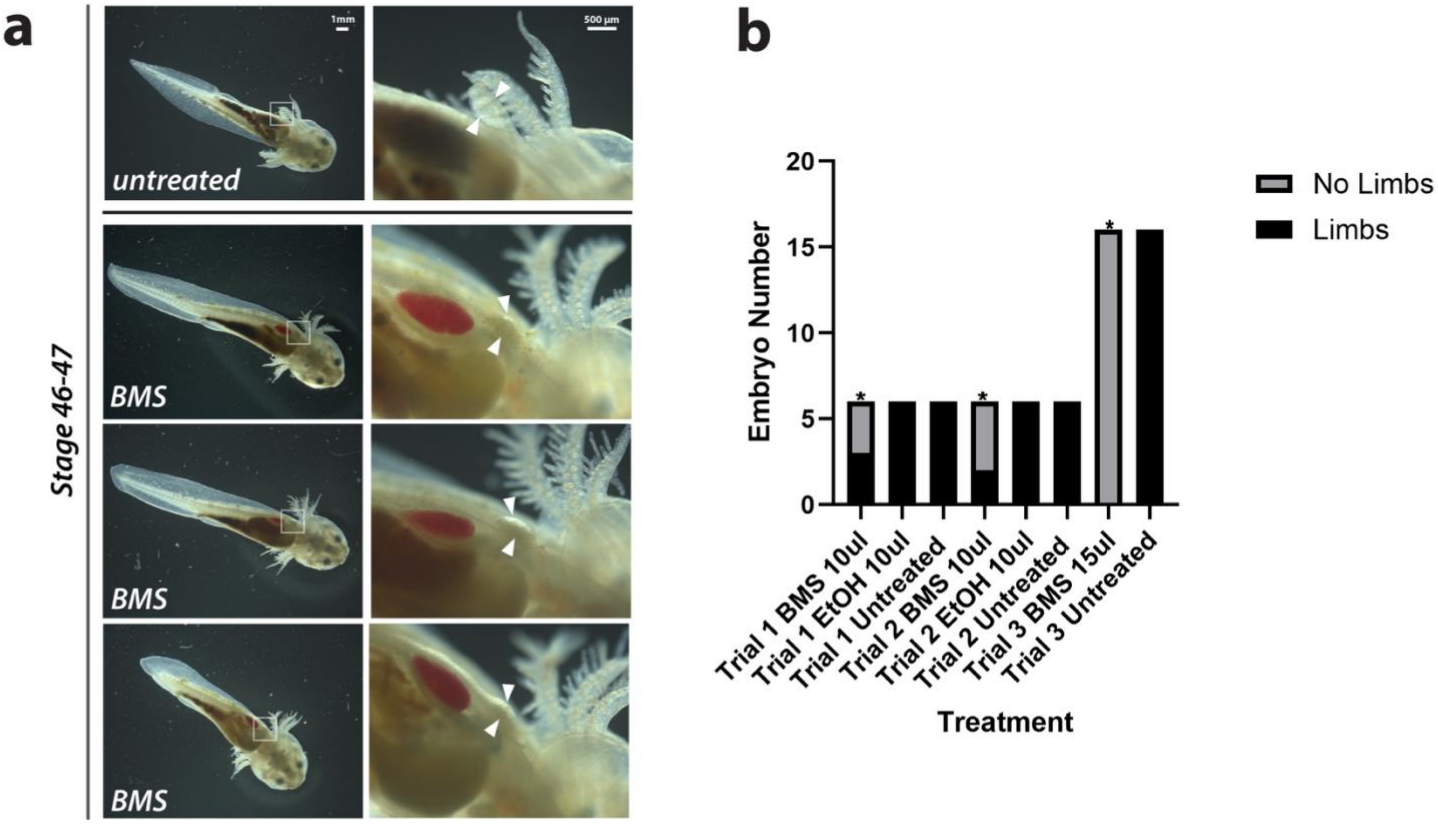



**Supplementary Figure 1. BMS treatment during axolotl limb development prevents limb development. (a)** Representative images of stage 46-47 animals (Nye et al., 2003) treated with BMS and limb bud defect phenotypes as previously described (Purushothaman et al., 2022). Arrows indicate limb bud outgrowth in untreated controls or failed limb bud outgrowth in BMS-treated embryos. Scale bar = 1mm. Inset scale = 500 µm. **(b)** Groups of embryos from the same clutch were treated with either 10 µl or 15µl of BMS per 50mL at the previously described 5mg/mL diluted in ethanol. Only the 15µl of BMS concentration reproduced a complete blockage to limb development in all embryos as previously described and was used as the concentration for all larval amputation or homeostatic limb treatments.

### Supp Fig. 2

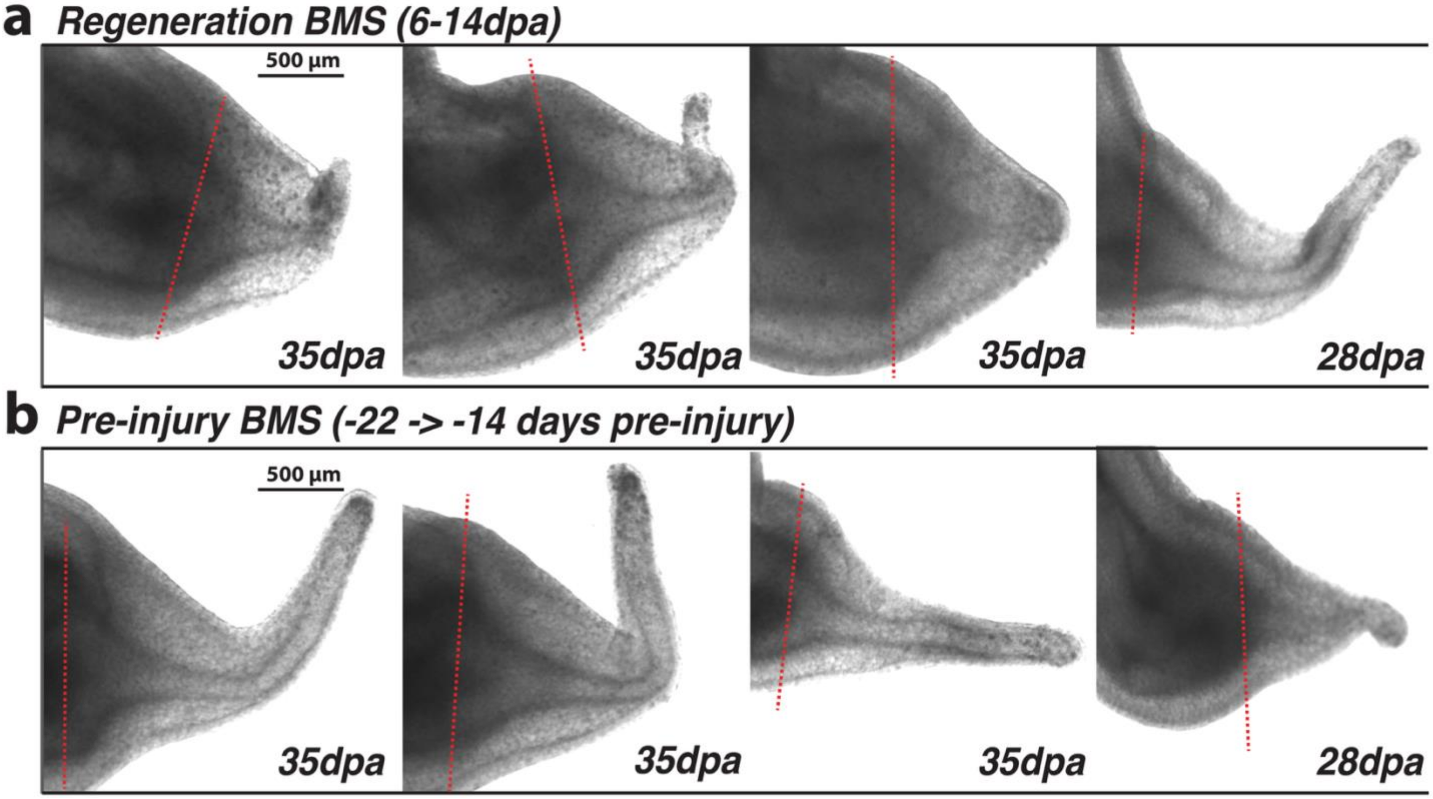


**Supplementary Figure 2. Spike formation during limb regeneration shows variable outgrowth shapes.** **(a)** Representative images of Regeneration BMS (6-14 dpa) limbs at 35 dpa. **(b)** Representative images of Pre-injury BMS (-22 → -14 days pre-injury) limbs at 35 or 28 dpa. Scale bar = 500µm. Red lines indicate amputation plane.

### Supp Fig. 3

#### *Xenopus laevis Regeneration*

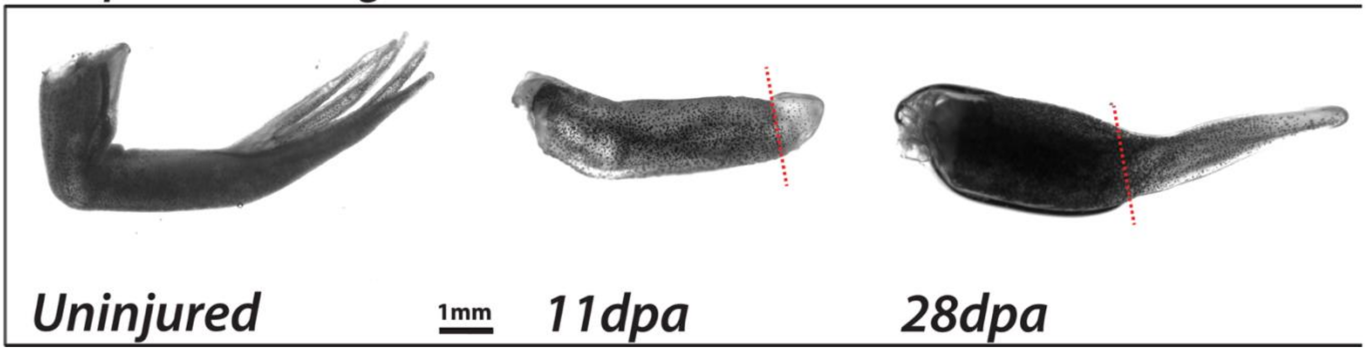


**Supplementary Figure 3. *Xenopus laevis* froglets form a spike during limb regeneration.** Brightfield images of uninjured *Xenopus laevis* froglet limbs (left), distal zeugopod amputations at 11 dpa (middle), or regenerated spikes at 28 dpa (right). Uninjured limbs are contralateral to regenerating limbs (middle, right). Scale bar = 1mm. Red lines indicate amputation plane.

### Supp Fig. 4

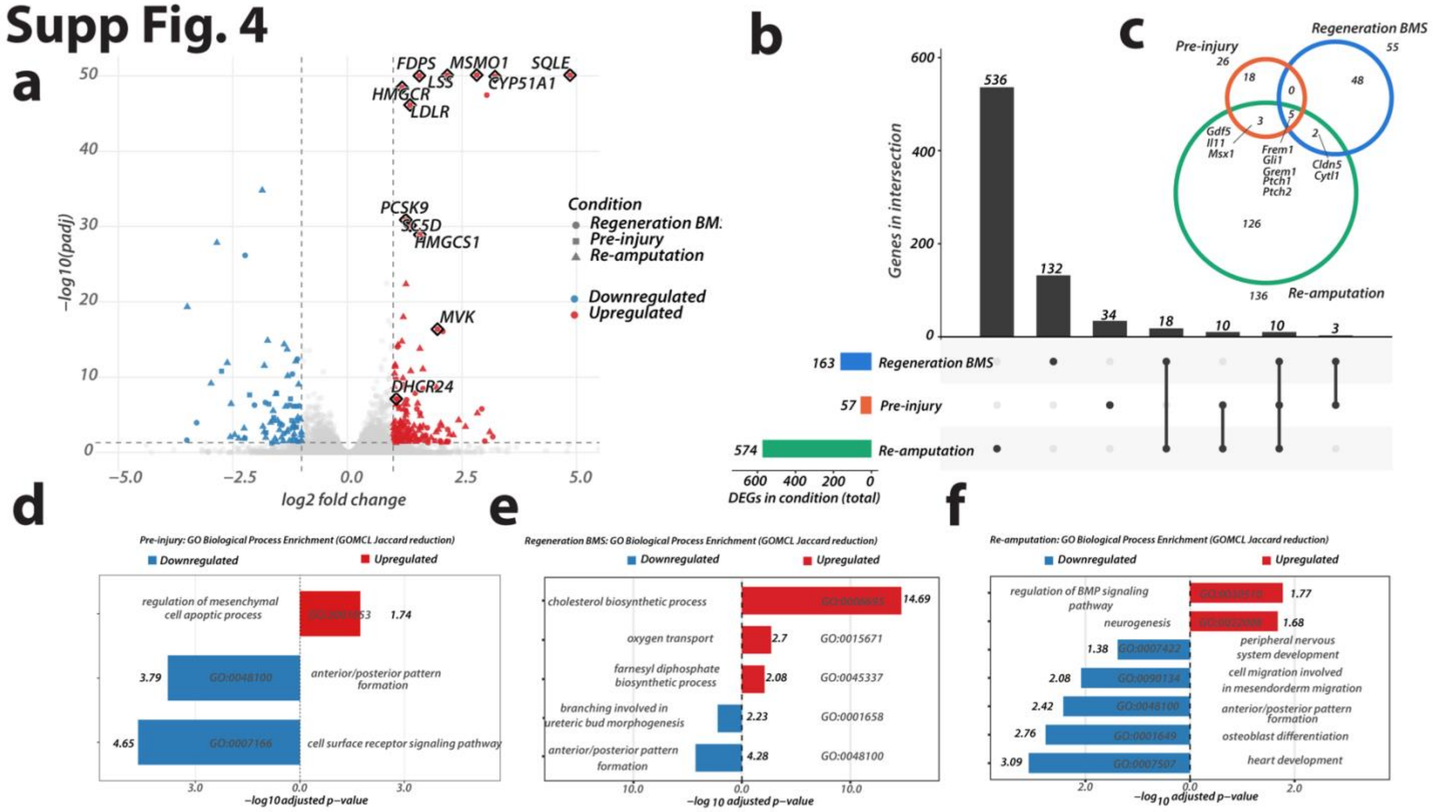



**Supplementary Figure 4. Transcriptomic analysis among BMS treatment paradigms. (a)** Joint volcano plot of DESeq2 up- and downregulated differentially expressed genes (DEGs) in BMS/Vehicle regeneration BMS, pre-injury BMS, and spike reamputation treatments collected at 10dpa. Plotted genes have |log2 fold change| >1 with padj < 0.05. Upregulated genes involved in cholesterol biosynthesis are indicated by black boxes and are only present in samples from regeneration BMS during regeneration. **(b)** Upset plot of shared and unique DEGs between BMS treatments |log2 fold change| >0.5 with padj < 0.05. **(c)** Venn diagram of each BMS treatment condition with circles scaled to the size of total DEGs |log2 fold change| >1 with padj < 0.05. Significant DEGs were 26 after pre-injury BMS (8 up/18 down), 55 after Regeneration BMS (44 up/11 down), and 136 after spike re-amputation (91 up/45 down). Shared DEGs between BMS treatments. *Gdf5, Il11, Msx1*:Pre-injury/Re-amputation. *Cldn5, Cytl1*: Regeneration BMS/Re-amputation. *Frem1, Gli1, Grem1, Ptch1, Ptch2*: All BMS Conditions. **(d-f)** Gene Ontology (GO) Analysis of biological process enrichment with Jaccard reduction in the top upregulated and downregulated DEGs for Pre-injury BMS **(d)**, Regeneration BMS **(e)**, and Spike re-amputation **(f)**.

### Supp Fig. 5

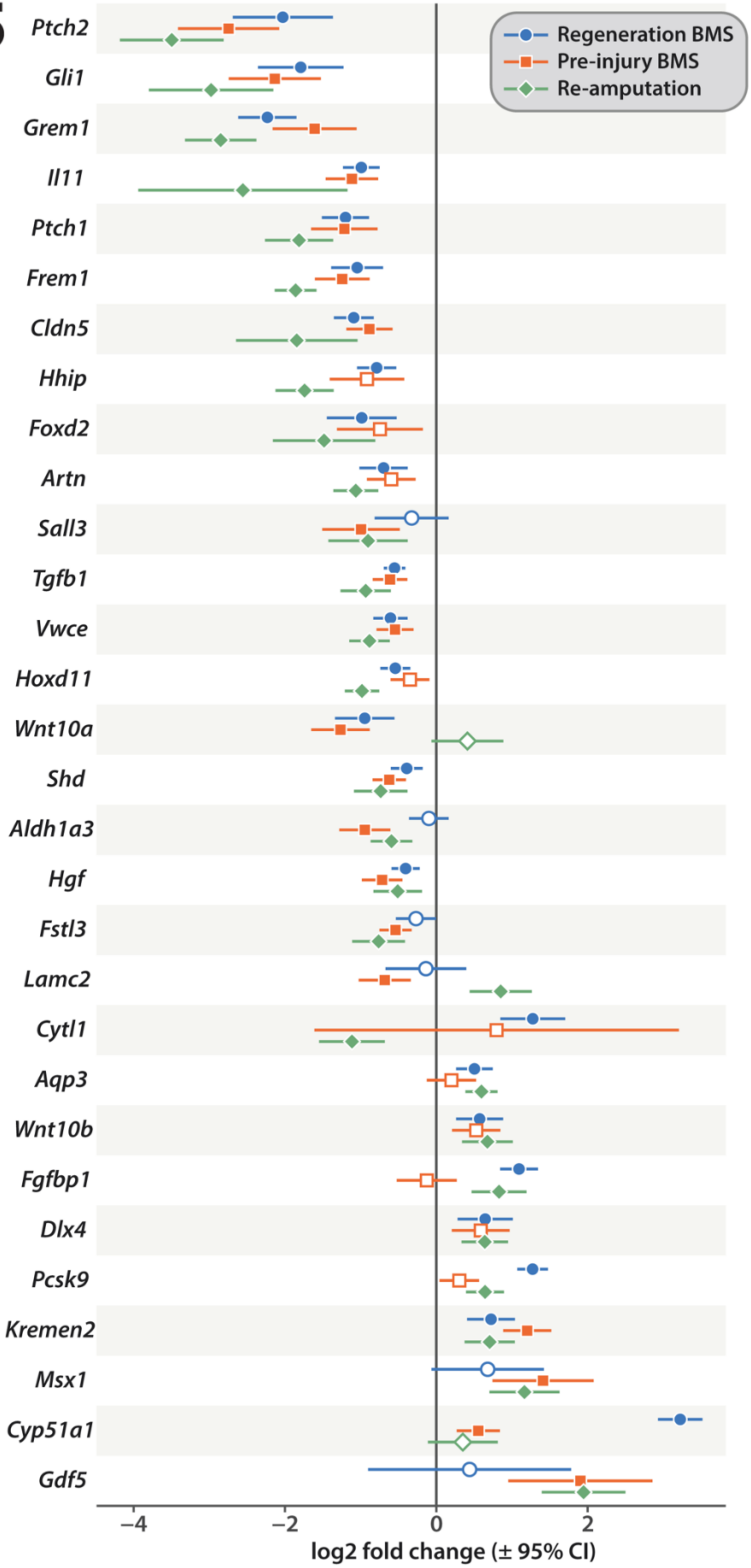

Regeneration BMS
Pre-injury BMS
Re-amputation
Ptch2
Gli1
Grem1
Il11
Ptch1
Frem1
Cldn5
Hhip
Foxd2
Artn
Sall3
Tgfb1
Vwce
Hoxd11
Wnt10a
Shd
Aldh1a3
Hgf
Fstl3
Lamc2
Cytl1
Aqp3
Wnt10b
Fgfbp1
Dlx4
Pcsk9
Kremen2
Msx1
Cyp51a1
Gdf5
−4
−2
0
2
log2 fold change (± 95% CI)

**Supplementary Figure 5. Forest plot of shared genes between BMS treatment paradigms.** Extended forest plot of DEGs shared between at least two treatment paradigms ($|\text{log2 fold change}| > 0.5$ with padj $< 0.05$). Points show DESeq2 $\log_2$FC (BMS/vehicle); bars represent 95% confidence interval ($\pm 1.96$xSE). Open symbols indicate padj $> 0.05$.

Supp Fig. 6

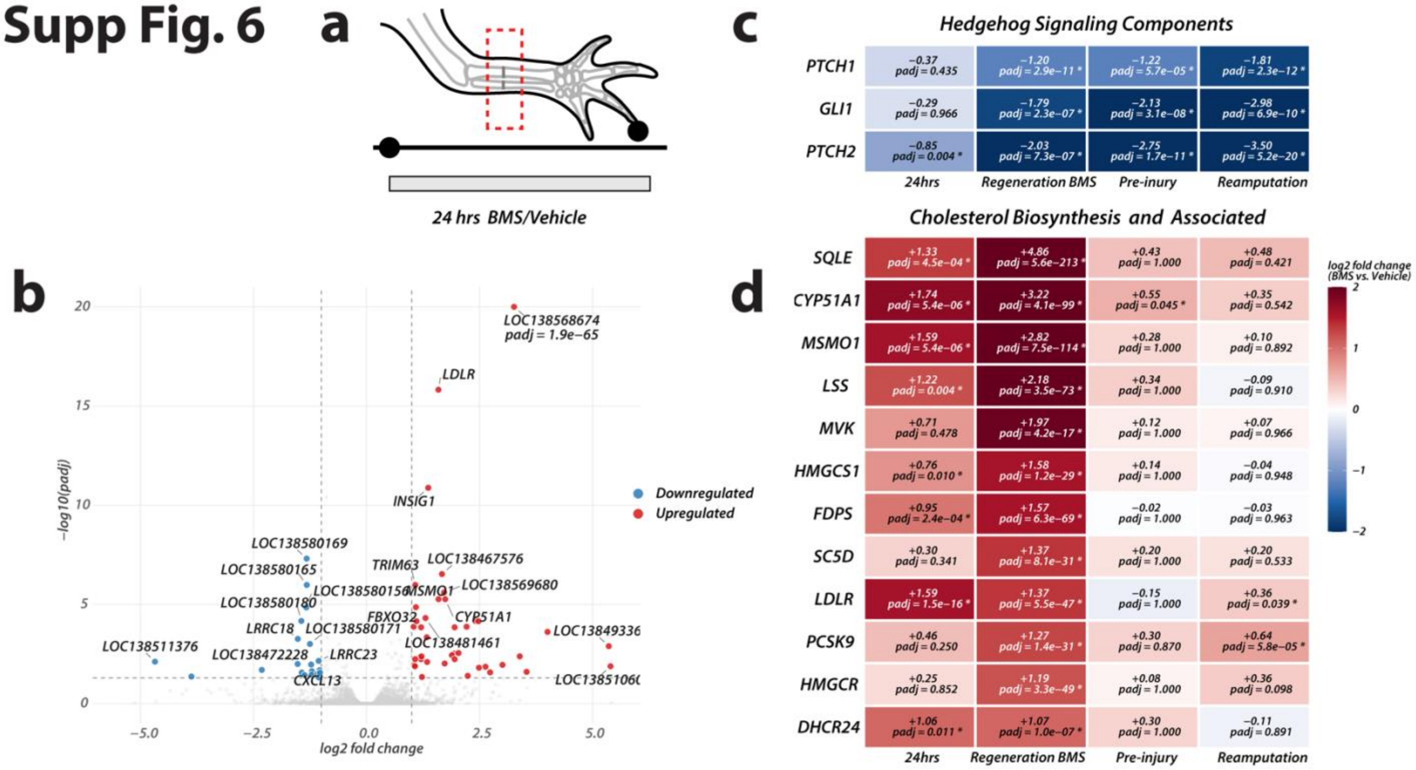


**Supplementary Figure 6. Homeostatic limbs treated with BMS for 24 hours show significant gene expression changes. (a)** Uninjured limbs treated with either BMS or vehicle control for 24 hours had approximately 1 mm of mid-zeugopod tissue collected equivalent to limb tissue collected for BMS-treated and regenerating limbs. Collection was performed in triplicate, with six limbs from three animals per replicate (18 animals and 36 limbs in total). **(b)** Volcano plot of 61 DEGs (41 up/20 down, padj $< 0.05$, |log2 fold change| $> 1$) in 24 hour BMS-treated limbs. This included the most significantly upregulated gene across all conditions LOC138568674 (padj=1.9e-65). **(c)** Hedgehog signaling components downregulated in 24 hour BMS treatment compared to other BMS treatment paradigms. *Ptch2* was the only 24 hour treatment DEG that reached a padj value of $<0.05$. **(d)** Heatmap comparing differential expression of a cholesterol biosynthesis gene set across BMS paradigms and 24 hour uninjured BMS treatment.

### Supp Fig. 7

***Collagens***

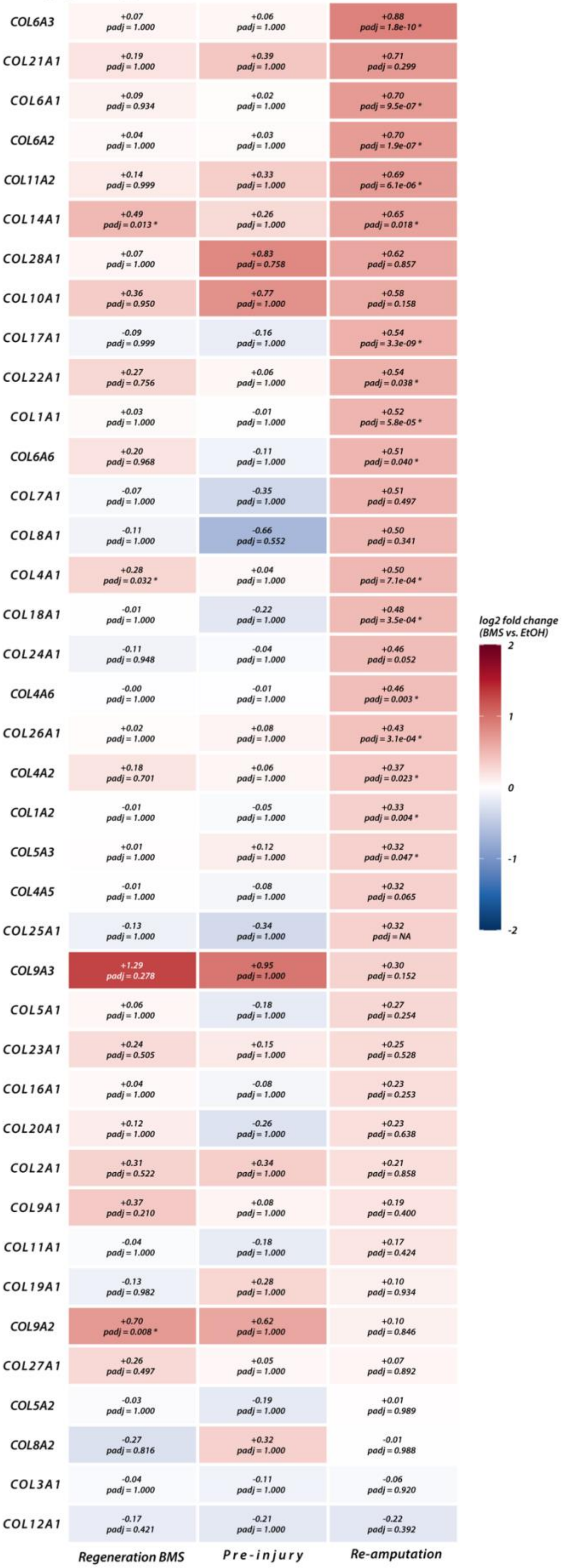

| | | | |
|---|---|---|---|
| COL6A3 | +0.07<br>padj = 1.000 | +0.06<br>padj = 1.000 | +0.88<br>padj = 1.8e-10 * |
| COL21A1 | +0.19<br>padj = 1.000 | +0.39<br>padj = 1.000 | +0.71<br>padj = 0.299 |
| COL6A1 | +0.09<br>padj = 0.934 | +0.02<br>padj = 1.000 | +0.70<br>padj = 9.5e-07 * |
| COL6A2 | +0.04<br>padj = 1.000 | +0.03<br>padj = 1.000 | +0.70<br>padj = 1.9e-07 * |
| COL11A2 | +0.14<br>padj = 0.999 | +0.33<br>padj = 1.000 | +0.69<br>padj = 6.1e-06 * |
| COL14A1 | +0.49<br>padj = 0.013 * | +0.26<br>padj = 1.000 | +0.65<br>padj = 0.018 * |
| COL28A1 | +0.07<br>padj = 1.000 | +0.83<br>padj = 0.758 | +0.62<br>padj = 0.857 |
| COL10A1 | +0.36<br>padj = 0.950 | +0.77<br>padj = 1.000 | +0.58<br>padj = 0.158 |
| COL17A1 | -0.09<br>padj = 0.999 | -0.16<br>padj = 1.000 | +0.54<br>padj = 3.3e-09 * |
| COL22A1 | +0.27<br>padj = 0.756 | +0.06<br>padj = 1.000 | +0.54<br>padj = 0.038 * |
| COL1A1 | +0.03<br>padj = 1.000 | -0.01<br>padj = 1.000 | +0.52<br>padj = 5.8e-05 * |
| COL6A6 | +0.20<br>padj = 0.968 | -0.11<br>padj = 1.000 | +0.51<br>padj = 0.040 * |
| COL7A1 | -0.07<br>padj = 1.000 | -0.35<br>padj = 1.000 | +0.51<br>padj = 0.497 |
| COL8A1 | -0.11<br>padj = 1.000 | -0.66<br>padj = 0.552 | +0.50<br>padj = 0.341 |
| COL4A1 | +0.28<br>padj = 0.032 * | +0.04<br>padj = 1.000 | +0.50<br>padj = 7.1e-04 * |
| COL18A1 | -0.01<br>padj = 1.000 | -0.22<br>padj = 1.000 | +0.48<br>padj = 3.5e-04 * |
| COL24A1 | -0.11<br>padj = 0.948 | -0.04<br>padj = 1.000 | +0.46<br>padj = 0.052 |
| COL4A6 | -0.00<br>padj = 1.000 | -0.01<br>padj = 1.000 | +0.46<br>padj = 0.003 * |
| COL26A1 | +0.02<br>padj = 1.000 | +0.08<br>padj = 1.000 | +0.43<br>padj = 3.1e-04 * |
| COL4A2 | +0.18<br>padj = 0.701 | +0.06<br>padj = 1.000 | +0.37<br>padj = 0.023 * |
| COL1A2 | -0.01<br>padj = 1.000 | -0.05<br>padj = 1.000 | +0.33<br>padj = 0.004 * |
| COL5A3 | +0.01<br>padj = 1.000 | +0.12<br>padj = 1.000 | +0.32<br>padj = 0.047 * |
| COL4A5 | -0.01<br>padj = 1.000 | -0.08<br>padj = 1.000 | +0.32<br>padj = 0.065 |
| COL25A1 | -0.13<br>padj = 1.000 | -0.34<br>padj = 1.000 | +0.32<br>padj = NA |
| COL9A3 | +1.29<br>padj = 0.278 | +0.95<br>padj = 1.000 | +0.30<br>padj = 0.152 |
| COL5A1 | +0.06<br>padj = 1.000 | -0.18<br>padj = 1.000 | +0.27<br>padj = 0.254 |
| COL23A1 | +0.24<br>padj = 0.505 | +0.15<br>padj = 1.000 | +0.25<br>padj = 0.528 |
| COL16A1 | +0.04<br>padj = 1.000 | -0.08<br>padj = 1.000 | +0.23<br>padj = 0.253 |
| COL20A1 | +0.12<br>padj = 1.000 | -0.26<br>padj = 1.000 | +0.23<br>padj = 0.638 |
| COL2A1 | +0.31<br>padj = 0.522 | +0.34<br>padj = 1.000 | +0.21<br>padj = 0.858 |
| COL9A1 | +0.37<br>padj = 0.210 | +0.08<br>padj = 1.000 | +0.19<br>padj = 0.400 |
| COL11A1 | -0.04<br>padj = 1.000 | -0.18<br>padj = 1.000 | +0.17<br>padj = 0.424 |
| COL19A1 | -0.13<br>padj = 0.982 | +0.28<br>padj = 1.000 | +0.10<br>padj = 0.934 |
| COL9A2 | +0.70<br>padj = 0.008 * | +0.62<br>padj = 1.000 | +0.10<br>padj = 0.846 |
| COL27A1 | +0.26<br>padj = 0.497 | +0.05<br>padj = 1.000 | +0.07<br>padj = 0.892 |
| COL5A2 | -0.03<br>padj = 1.000 | -0.19<br>padj = 1.000 | +0.01<br>padj = 0.989 |
| COL8A2 | -0.27<br>padj = 0.816 | +0.32<br>padj = 1.000 | -0.01<br>padj = 0.988 |
| COL3A1 | -0.04<br>padj = 1.000 | -0.11<br>padj = 1.000 | -0.06<br>padj = 0.920 |
| COL12A1 | -0.17<br>padj = 0.421 | -0.21<br>padj = 1.000 | -0.22<br>padj = 0.392 |
| | Regeneration BMS | Pre-injury | Re-amputation |

**Supplementary Figure 7. Collagen genes significantly upregulated following spike re-amputation.** Heatmap of 38 collagen genes detected in all three BMS conditions following DESeq2 analysis. 16 collagen genes upregulated specifically in re-amputation (padj<0.05); *Col1a1, Col1a2, Col4a1, Col4a2, Col4a6, Col5a3, Col6a1-3, Col6a6, Col11a2, Col14a1, Col17a1, Col18a1, Col22a1, Col26a1*. Three collagen genes, *Col4a1, Col9a2, Col14a1,* were also significantly upregulated in Regeneration BMS treatment. *Col25a1* read counts were below filtering thresholds in spike re-amputation samples and it was not analyzed for significance.

### Supp Fig. 8

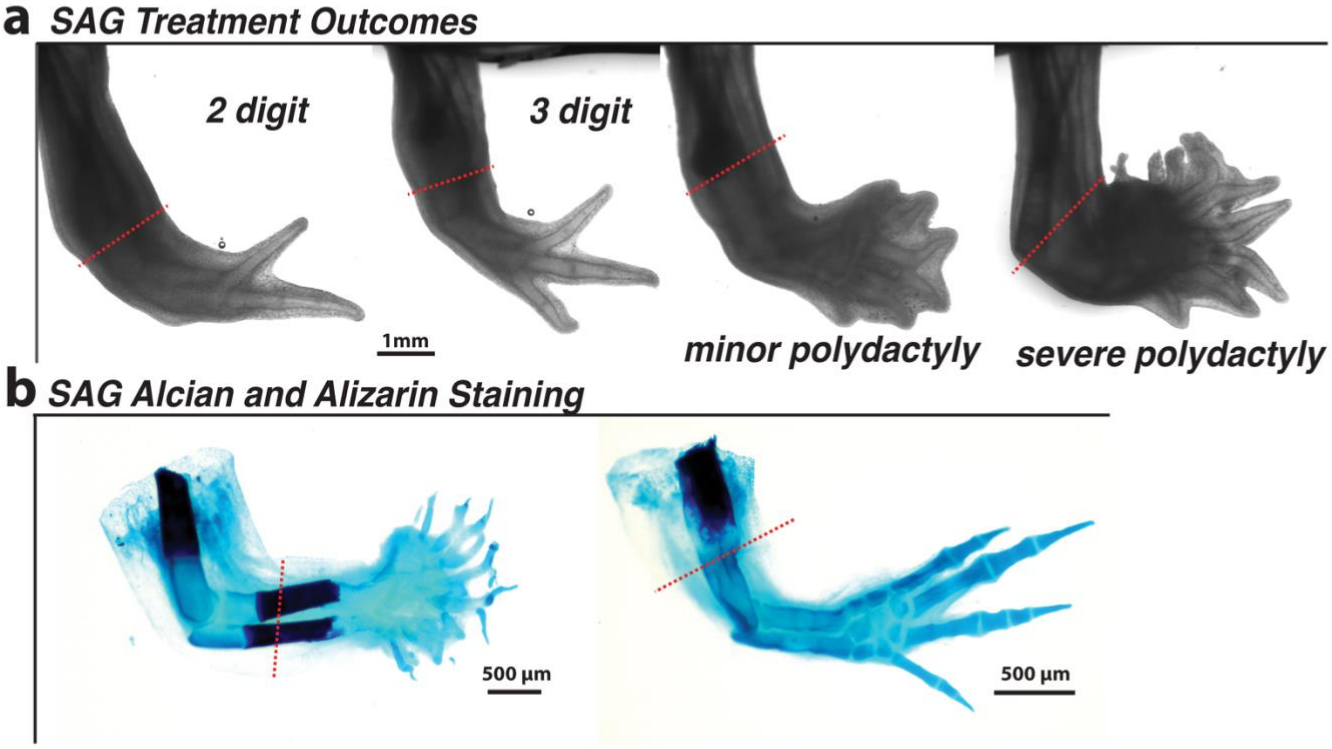


**Supplementary Figure 8. SAG treatment induces variable digit patterning in BMS and control limbs. (a)** Representative images of regeneration outcomes following SAG treatment in both BMS spikes and control limbs demonstrating 2 digits (left), 3 digits (middle left), minor polydactyly (middle right, scored as 5 digits or minor digit branching), or severe polydactyly (right, scored as 6 or more digits). Scale bar = 1mm. **(b)** Alcian blue (cartilage) and Alizarin red (calcified tissue) stained limbs at 35dpa following SAG treatment of controls (left) and BMS treated spikes (right). SAG treated limbs form excess cartilage projections within the autopod and distorted carpals and metacarpals. Limbs correspond to the representative images in Figure 5a. Scale bar = 500μm. Red lines indicate amputation plane.
